# Bottom-up input robustly drives cortical burst firing

**DOI:** 10.64898/2026.12.21.775914

**Authors:** Vincent D. Tang, Raul Mojica Soto-Albors, Courtney Yaeger, Mila N. Halgren, Shang Gao, Mark T. Harnett

**Affiliations:** McGovern Institute for Brain Research, MIT, Cambridge, MA, USA; Department of Brain and Cognitive Sciences, MIT, Cambridge, MA, USA

## Abstract

Burst firing in cortical pyramidal neurons has been widely proposed to arise through coincident input to the apical dendritic tuft and the soma. This arrangement would provide a privileged output mode to convey specific information about top-down input. However, the contribution of this mechanism to burst firing in the awake neocortex remains unclear. Here we combined Neuropixels recordings, targeted optogenetic perturbations, and in vivo whole-cell recordings in mouse primary visual cortex to investigate the contributions of feedforward and feedback-associated apical dendritic input to burst firing. We found that bursts were highly prevalent across cortical layers and strongly recruited by classical bottom-up visual stimuli with response latencies consistent with rapid feedforward drive. Inverse stimuli, previously shown to preferentially engage active apical dendritic events, did not increase burst firing relative to classical stimuli. Moreover, optogenetic inhibition of the apical tuft had only modest effects on burst fraction and did not preferentially disrupt inverse tuning. Whole-cell recordings revealed distinct subthreshold dynamics preceding bursts and tonic spikes, with bursts arising from more rapid membrane depolarization. Together, these findings demonstrate that rapid feedforward drive robustly recruits sensory-evoked bursting in awake V1, challenging the prevailing view that cortical bursts predominantly arise through feedback-driven apical coincidence mechanisms.

## Introduction

High frequency bursts of action potentials (APs) occur across species, brain regions, and cell types, where they play key roles in neural computation and plasticity (Alitto et al., 2005; Cattaneo et al., 1981; Clarke and Maler, 2017; Contreras et al., 1992; Guido et al., 1992; Harris et al., 2001; Kepecs et al., 2002; Kepecs and Lisman, 2003; Krahe and Gabbiani, 2004; Larkum, 2013; Lisman, 1997; Lowet et al., 2023; Metzen et al., 2016; Metzner et al., 1998; Oswald et al., 2004; Reinagel et al., 1999; Senzai et al., 2019; Sherman, 2001). Bursts can improve the fidelity of neural output (Lisman, 1997; Williams and Stuart, 1999), facilitate long-term synaptic changes (Bittner et al., 2017; Pike et al., 1999), and amplify salient or unexpected inputs (Alitto et al., 2005; Llinás and Steriade, 2006; Sherman, 2001). Despite their important computational roles, the mechanisms underlying burst generation in the awake neocortex remain poorly understood.

Two broad mechanisms have been proposed to account for burst generation in cortical pyramidal neurons (PNs). The prevailing view is that burst generation arises through coincident inputs to apical dendrites and the soma (Larkum, 2013; Larkum et al., 2009, 1999; Major et al., 2013; Takahashi et al., 2016), or strong inputs to the apical tuft alone (Larkum et al., 1999; Larkum, 2013). This two-compartment bursting model is derived largely from ex vivo studies of layer 5 (L5) PNs, which have shown that activation of supralinear voltage-gated conductances in the distal apical tuft facilitates somatic burst firing (Schiller et al., 1997; Williams and Stuart, 1999; Larkum et al., 1999, 2009). The apical tuft dendrites of L5 PNs arborize extensively in layer 1 (L1), which receives top-down projections from higher-order cortical and thalamic areas (Felleman and Van Essen, 1991; Petreanu et al., 2009; Manita et al., 2015; Schuman et al., 2021; Huang et al., 2024). Together, these functional and anatomical properties have led to the prominent hypothesis that bursts represent a privileged output mode for top-down information (Larkum, 2013; Naud and Sprekeler, 2018). Based on this framework, top-down bursts have been theorized to enable information multiplexing, predictive processing, and hierarchical learning in the brain (Greedy et al., 2022; Guerguiev et al., 2017; Körding and König, 2001; Naud and Sprekeler, 2018; Payeur et al., 2021; Richards et al., 2019).

An alternative possibility is that bursts emerge from more general properties of neuronal excitability (Kepecs and Wang, 2000; Kepecs et al., 2002; Miko et al., 2025). In this model, burst firing does not depend primarily on apical tuft inputs, but can instead be driven by strong somatic depolarization (Connors et al., 1982; Williams and Stuart, 1999) or regenerative integration of inputs in the basal dendrites (Major et al., 2008; Polsky et al., 2009; Schiller et al., 2000). Under this framework, bursts have been proposed to act as input-slope detectors, occurring preferentially when synaptic input rises rapidly, including during strong feedforward drive (Kepecs et al., 2002; Miko et al., 2025).

These two mechanisms are not mutually exclusive, but the predominant recruitment of one or the other in the awake cortex has important implications for our understanding of single-cell and circuit computation. If bursts are driven primarily by apical integration, they should be preferentially recruited by top-down or feedback-related signals and suppressed by inhibition of the apical tuft (Shai et al., 2015). If instead bursts arise largely from more general biophysical mechanisms, they should be prominent during periods of strong or rapidly increasing feedforward drive and present in pyramidal neurons across neocortical laminae, including those without extensive dendritic arborization in L1. This distinction is particularly important because many models of cortical information processing and learning assign a central role to apical dendritic coincidence detection, using bursts to signal the conjunction of feedforward input with feedback, contextual, or teaching signals (Greedy et al., 2022; Guerguiev et al., 2017; Körding and König, 2001; Naud and Sprekeler, 2018; Payeur et al., 2021; Richards et al., 2019; Siegel et al., 2000). In contrast, excitability-based accounts propose that burst firing serves a more general role in neural communication, for example by increasing the reliability of information transmission or encoding the strength and rate of change of synaptic input (Lisman, 1997; Kepecs et al., 2002; Zeldenrust et al., 2018). These contrasting predictions have yet to be directly tested in awake animals using stimuli and perturbations that differentially drive bottom-up and top-down inputs, in part due to the difficulty of resolving burst firing in extracellular recordings (Connors et al., 1982; Fee et al., 1996; McCormick et al., 1985).

The mouse primary visual cortex (V1) offers a powerful system for testing these predictions. Classical receptive-field stimulation recruits feedforward visual pathways (Niell and Stryker, 2008; Lien and Scanziani, 2013; Sun et al., 2016), including thalamic inputs that preferentially target proximal apical oblique dendrites of L5 pyramidal neurons (Yaeger et al., 2024). Conversely, inverse stimuli evoke responses that are temporally delayed and require higher-order visual areas (Keller et al., 2020; Kirchberger et al., 2023). Although top-down influences on V1 can arise through multiple pathways and mechanisms, inverse stimuli provide a prominent and experimentally tractable form of extra-classical feedback. Previous studies have shown that V2 axons in layer 1 of V1 carry the requisite information to generate inverse tuning (Keller et al., 2020), and that inverse stimuli preferentially engage active apical dendritic events in L5 pyramidal neurons (Fişek et al., 2023), in line with previous theoretical models linking apical inputs to burst firing and extra-classical responses (Siegel et al., 2000). However, whether this increase in top-down visual drive leads to increased burst firing in awake cortex remains unknown. We therefore combined Neuropixels electrophysiology, targeted optogenetic perturbations, and in vivo whole-cell recordings to test if burst firing in awake mouse V1 requires apical dendritic input and whether bursts preferentially encode top-down or bottom-up visual inputs.

Contrary to the prevailing two-compartment bursting model, we find that bursts are rapidly and robustly driven by classical bottom-up visual stimuli, are not preferentially increased by inverse stimuli, and are only weakly affected by apical tuft inhibition. Whole-cell recordings during both naturalistic movie and classical receptive-field stimulation further show that bursts are preceded by faster pre-spike depolarization than tonic spikes, consistent with strong and rapid perisomatic drive. Together, our results support a prominent contribution from rapid feedforward drive to sensory-evoked bursting in awake V1, without a predominant requirement for feedback-associated apical coincidence mechanisms.

## Results

We first asked whether burst firing could be reliably identified in awake cortical extracellular recordings (Fig. 1a). Because consecutive spikes within a burst often show progressive waveform attenuation (Connors et al., 1982; Fee et al., 1996; McCormick et al., 1985), standard spike sorting can under-detect burst spikes and over-split bursting neurons into multiple units (Harris et al., 2000; Lewicki, 1998). We therefore combined automated sorting (Pachitariu et al., 2024, 2023) with extensive manual curation to recover burst events from our Neuropixels recordings (Fig. 1b). For each neuron, we assessed spike time cross-correlograms (CCGs) for all units on adjacent channels, and identified putative over-split bursts based on low-refractory period spiking and asymmetric CCGs. We then inspected waveform similarity metrics and raw traces to verify that the putative over-split units consistently spiked within high frequency sequences of APs before merging (see Methods, Fig. 1b). To directly validate extracellular burst identification, we analyzed an independent dataset (Marques-Smith et al., 2018) of simultaneous in vivo Neuropixels and juxtacellular recordings (Extended Data Fig. 1) using the same spike sorting and manual curation pipeline. Among neurons that could be reliably matched to an extracellularly isolated unit (n = 6; see Methods), false-positive rates were low for both tonic and burst spikes (1.1% and 5.0%, respectively). Burst spikes were detected less reliably than tonic spikes (72.4% versus 93.1%, P = 0.031) due to a progressive decrease in detectability across consecutive spikes within a burst. Thus, the principal limitation of extracellular burst detection was the incomplete recovery of later spikes within bursts, which can lead to an underestimation of burst length and burst-associated spike output.

**Figure 1.**
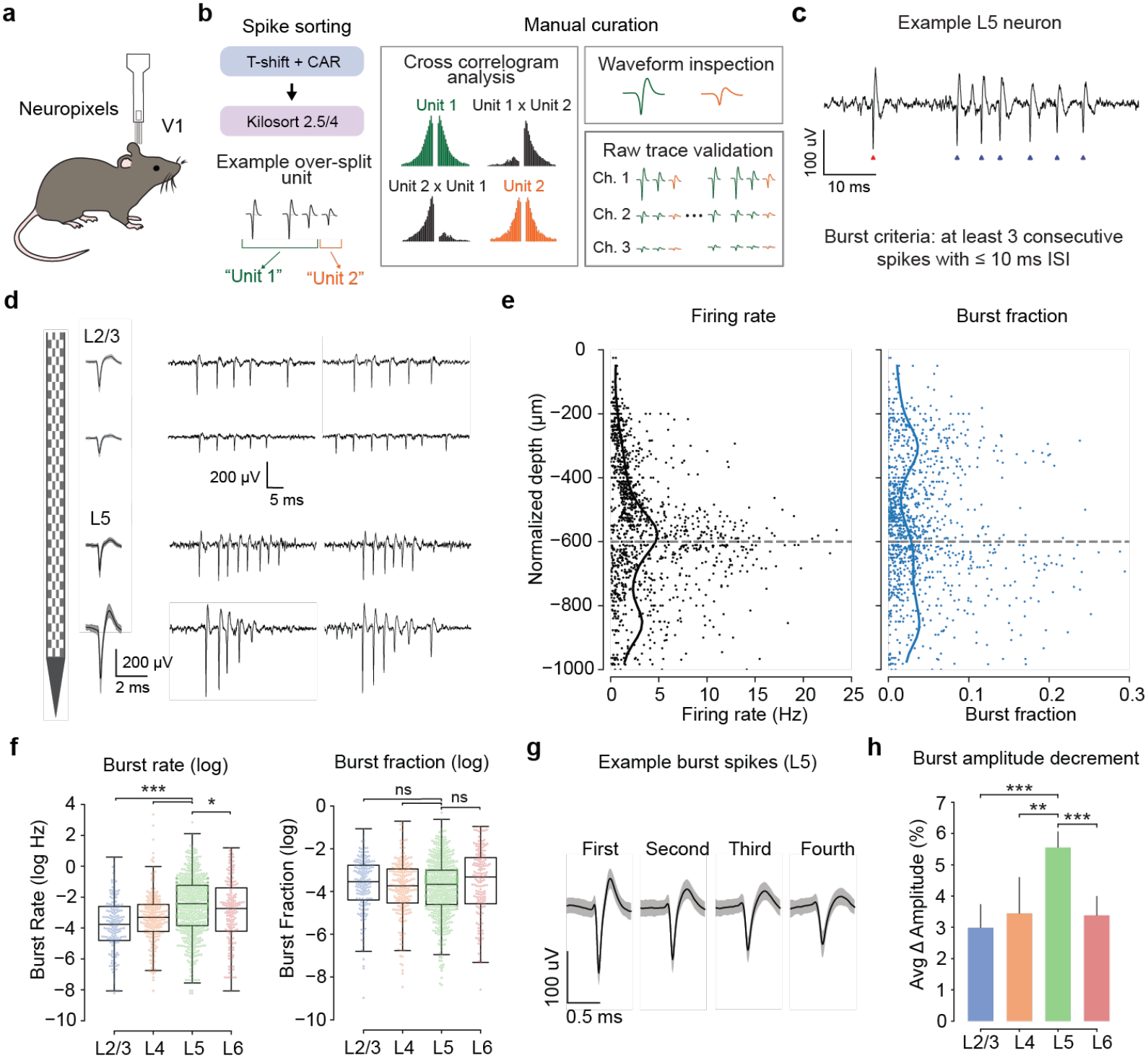
Detection and characterization of burst firing in neocortex with Neuropixels. **a.** Schematic of extracellular electrophysiological recording in the primary visual cortex of awake, head-fixed mice with both acute Neuropixels 1.0 and chronically implanted Neuropixels 2.0 probes. **b.** Pipeline for spike sorting and manual curation to merge over-split bursting units. **c.** Example L5 burst with criteria. **d.** Example bursts for L2/3 and L5 neurons. **e.** Firing rate (left) and burst fraction (right) as a function of normalized cortical depth (see Methods; n = 1303 neurons, 7 mice). Black and blue lines represent the median firing rate and burst fraction, respectively. Gray dashed lines indicate the L5 MUA peak. **f.** Burst spike rate (left) and burst fraction (right) across cortical layers. Two-sided Mann–Whitney U-tests with Bonferroni correction for burst spike rate: L5 versus L2/3, P = 7.17 × 10⁻¹⁸; L5 versus L4, P = 5.97 × 10⁻⁸; L5 versus L6, P = 0.04. Burst fraction: L5 versus L2/3, P = 0.59; L5 versus L4, P = 1; L5 versus L6, P = 0.12. **g.** Averaged waveforms of consecutive burst spikes for an example L5 neuron. **h.** Average amplitude decrement across consecutive burst spikes as a function of cortical layer (Wilcoxon signed-rank tests with Bonferroni correction: L2/3, P = 1.32 × 10⁻⁸; L4, P = 5.35 × 10⁻⁶; L5, P = 1.01 × 10⁻²⁸; L6, P = 4.54 × 10⁻¹¹; two-sided Mann–Whitney U-tests with Bonferroni correction: L5 versus L2/3, P = 6.16 × 10⁻⁷; L5 versus L4, P = 0.0016; L5 versus L6, P = 4.57 × 10⁻⁵).

After merging, waveform quality control, and removing putative fast spiking interneurons, we found high-frequency bouts of APs in neurons across all cortical layers (Fig. 1c,d). For this study, we defined bursts as events in which at least three consecutive APs occurred with an inter-spike interval ≤ 10 ms (Fig. 1c). Although the precise criteria used to define burst firing has been debated (Friedenberger et al., 2023; Krahe and Gabbiani, 2004; Williams et al., 2021), we chose this reasonably stringent definition to focus on high-frequency spiking events most consistent with prior work (De Kock and Sakmann, 2008; de Kock et al., 2021). To quantify the prevalence of spikes in bursts relative to total firing, we defined the burst fraction as the number of burst spikes divided by the total number of APs. We found that burst firing was readily detectable across all cortical layers in awake mouse V1 (n = 1303 neurons across 7 mice, Fig. 1d,e). The largest absolute number of burst spikes occurred in L5, although burst fraction was not elevated in L5 after normalization by overall firing (Fig. 1f). Thus, high-frequency burst firing is a common feature of awake cortical activity, rather than a rare or L5-specific feature.

Consecutive spikes within a burst exhibited decrementing waveform amplitudes (Fig. 1g,h), consistent with previous descriptions of waveform variability during short bouts of high-frequency firing (Fee et al., 1996). This effect was observed across all layers, but was largest in L5, where it could be quite dramatic (>50% decrease; Fig. 1h). In a subset of acute Neuropixels 1.0 recordings made perpendicular to the cortical surface, we quantified the extent of action potential backpropagation along the probe as a function of spike position within each burst (Extended Data Fig. 2a). Consecutive spikes within a burst showed progressively reduced backpropagation along the dendritic axis (Extended Data Fig. 2b,c), consistent with previous extracellular measurements (Bereshpolova et al., 2007; Jia et al., 2019) and with the assignment of amplitude attenuated burst spikes to their appropriate units. Together, these analyses validate our extracellular identification of burst events and establish that burst firing is prevalent across cortical layers in awake V1.

### Classical visual stimuli rapidly drive burst firing

We next asked whether classical receptive field (RF) centered visual stimulation recruits burst firing. Surprisingly, this kind of analysis has not previously been reported in the literature to the best of our knowledge. If rapid feedforward excitation is sufficient to recruit bursting without a predominant requirement for apical coincidence detection, bursts should be prominent during the initial classical visual response. To test this prediction, we examined burst and tonic spiking in response to RF-centered Gabor stimuli in awake mouse V1 (Fig. 2a). We first mapped the classical RF of each neuron using spatially offset Gabor patches and restricted further analyses to RF-centered stimuli (Fig. 2a). Across recordings from 7 mice, 481 of 726 Gabor tuned neurons exhibited evoked bursts and were included in these analyses.

**Figure 2.**
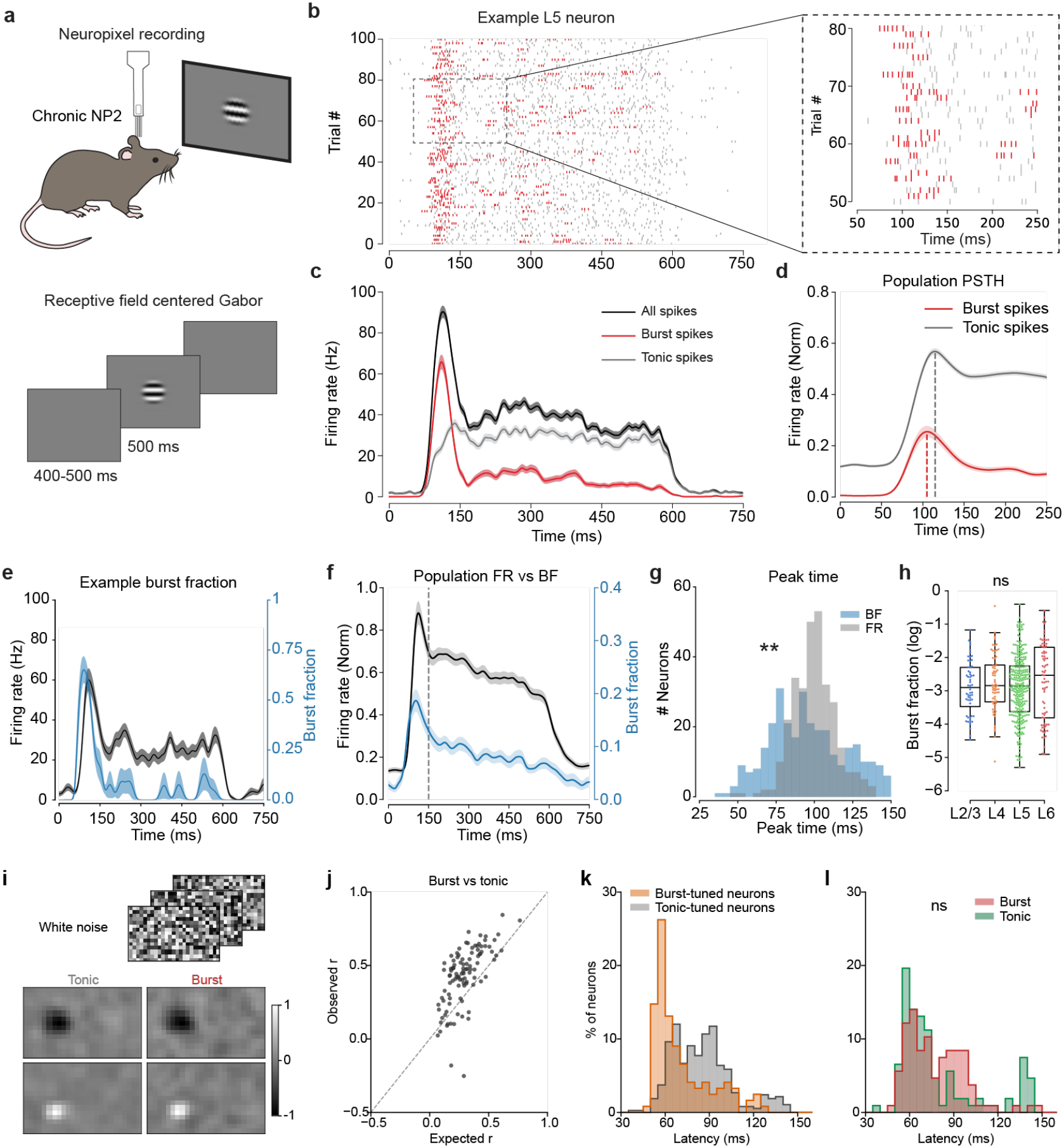
Classical visual stimuli rapidly drive burst firing. **a.** Experimental design. Chronic Neuropixels 2.0 recordings in V1 during Gabor stimulation. Receptive fields (RFs) for each neuron were mapped using spatially offset Gabor patches. Stimuli were presented for 500 ms, interleaved by a 400–500 ms jittered gray screen. Analyses were performed on RF-centered stimuli for each neuron. **b.** Raster plot showing burst and tonic spikes of an example neuron in response to RF-centered Gabor stimuli. Inset: expanded view of the initial visual response. **c.** Peri-stimulus time histogram (PSTH) for the neuron in b. The burst spike PSTH represents the trial-averaged rate of all burst spikes (see Methods). **d.** Population PSTHs of burst and tonic spikes for Gabor-tuned neurons with a significant burst fraction peak (n = 481 neurons, 7 mice). Dashed lines indicate the mean peak latency of each spike type across the population. **e.** Firing rate (FR) and burst fraction (BF) of an example neuron. **f.** Population firing rate and burst fraction for the neurons in d. **g.** Distribution of burst fraction and firing rate latencies for neurons with an early bursting response (burst fraction peak within 150 ms of Gabor onset, n = 307/481 neurons; two-sided paired Wilcoxon signed-rank test, P = 1.55 × 10⁻⁵). **h.** Gabor-evoked burst fraction across cortical layers (two-sided Mann–Whitney U-tests with Bonferroni correction, all corrected P = 1.0). **i.** Schematic of spatiotemporal white-noise stimulation (top) and example tonic and burst spike-triggered averages (tSTAs and bSTAs, respectively; bottom). Examples show neurons with OFF (top row) and ON (bottom row) receptive fields. STAs are shown at the peak temporal lag of the tSTA and normalized to their respective maximum absolute amplitudes. **j.** Observed spatial correlation between tSTAs and bSTAs compared with the correlation expected from sampling noise (see Methods). Each point represents a neuron with significant tonic and burst tuning (n = 104 neurons, 8 mice). Dashed line indicates unity. The observed correlation was consistent with sampling from a shared spatial receptive field in 100/104 neurons. **k.** Distribution of all-spike tuning latencies for neurons with significant burst tuning (n = 122 neurons) and neurons with tonic tuning alone (n = 375 neurons; two-sided Mann–Whitney U-test, P = 1.6 × 10⁻¹⁴). **l.** Distribution of tonic and burst tuning latencies for neurons with significant tuning for both spike types (n = 107 neurons; two-sided paired Wilcoxon signed-rank test, P = 0.066).

We decomposed the stimuli-evoked firing rate into a burst spike rate (trial-averaged rate of burst spikes) and a tonic spike rate and compared their responses. Burst spikes were robustly evoked by Gabor stimuli, and were asymmetrically biased toward the onset of the tonic response (Fig. 2b–d). To quantify burst output independently from overall firing rate, we calculated the burst fraction of the Gabor evoked response (see Methods, Fig. 2e). The majority of these neurons (307/481 neurons, 63.8%) exhibited an increase in burst fraction within 150 ms of stimulus onset. In these early-bursting neurons, burst fraction peaked significantly earlier than overall firing rate (P = 1.55 × 10^-5^, Fig. 2f,g), indicating that bursts are concentrated in the initial phase of the sensory response rather than appearing as a delayed component more consistent with feedback recruitment. A k-means clustering analysis of burst-fraction and firing-rate latencies yielded a similar result, with most visually responsive neurons assigned to an early-bursting cluster (Extended Data Fig. 3a–c). The average burst fraction in response to Gabor stimuli was similar across cortical layers (Fig. 2h), indicating that bottom-up evoked bursts are not unique to L5. To further characterize these early evoked bursts, we quantified burst event rate, burst-spike rate, mean burst length, and burst probability per trial (Extended Data Fig. 4). These results were robust to alternative definitions of burst firing (Extended Data Fig. 5).

We next asked whether this early increase in burst firing could be explained simply by firing rate. To do so, we used a Poisson model to generate simulated spike trains matched to the time-varying firing rate of each neuron (Extended Data Fig. 6). The Poisson model failed to capture both the heterogeneity and the time course of visually evoked bursting. Across individual neurons, the model produced substantial deviations between the observed and predicted burst spike rates and burst fractions. The model underestimated the early increase in burst output across the population. Thus, stimulus-evoked burst firing could not be explained by firing rate alone. We also examined the influence of locomotion on visually evoked burst firing. Locomotion significantly increased visually evoked firing rate without a corresponding change in burst fraction (Extended Data Fig. 7a–d). Interestingly, burst fraction during the intertrial interval was significantly reduced during locomotion. Thus, locomotion modulated neuronal activity without preferentially enhancing visually evoked burst firing.

Because Gabor stimuli were presented at a fixed temporal phase (see Methods), the response latency was likely overestimated compared to more extensive phase-jittered presentations (Keller et al., 2020). To further characterize the spatial tuning and response latency of burst firing, we performed an additional set of experiments using spatiotemporal white-noise stimuli (Chichilnisky, 2001). We calculated tonic and burst spike-triggered averages (tSTAs and bSTAs, respectively) and identified 107 neurons (n = 8 mice) with significant tuning for both spike types. Burst-derived STAs exhibited classical ON and OFF receptive fields (Fig. 2i) and showed strong spatial correspondence with tSTAs. The observed spatial correlations were consistent with sampling from a shared receptive field in 100 of 104 neurons for which a shuffled control could be calculated (Fig. 2j, see Methods). Furthermore, neurons with significant bSTAs exhibited shorter tuning latencies than neurons with tonic tuning alone (median latencies of 62.4 and 84.5 ms, respectively; Fig. 2k). Within neurons exhibiting both tonic and burst tuning, both spike types exhibited short tuning latencies that did not differ significantly (median latencies of 67.7 and 73.2 ms, respectively; Fig. 2l), consistent with rapid LGN-driven input to V1 (Niell and Stryker, 2008; Durand et al., 2016). Together, these results demonstrate that burst spikes carry classical receptive-field information and are robustly recruited during the early feedforward component of the visual response.

### Inverse stimuli do not preferentially drive bursts

We next tested a central prediction of models in which feedback-associated apical dendritic integration preferentially recruits burst firing. Previous experiments demonstrated that inverse stimuli recruit delayed feedback-dependent responses and preferentially engage local active apical dendritic events (Keller et al., 2020; Fişek et al., 2023). Thus, without necessarily isolating apical dendritic input, inverse stimuli provide a means of preferentially recruiting active apical dendritic mechanisms relative to classical RF-centered stimuli. We therefore expected that, if these dendritic mechanisms predominantly drive burst output, inverse stimulation would elicit a greater burst fraction than classical RF-centered stimulation. To test this prediction, we compared burst firing evoked by RF-centered Gabor and inverse stimuli (Fig. 3a). We first mapped RFs using both stimulus classes and restricted subsequent analyses to neurons with significant inverse tuning (see Methods). Consistent with previous reports, many V1 neurons exhibited inverse tuning, defined as a larger response to a masked full-field grating centered on the receptive field than to a full-field grating alone (n = 153 neurons, 7 mice) (Keller et al., 2020). As expected for a feedback-driven visual response, inverse stimuli elicited firing with a delayed onset relative to Gabor stimuli (Fig. 3b,c).

**Figure 3.**
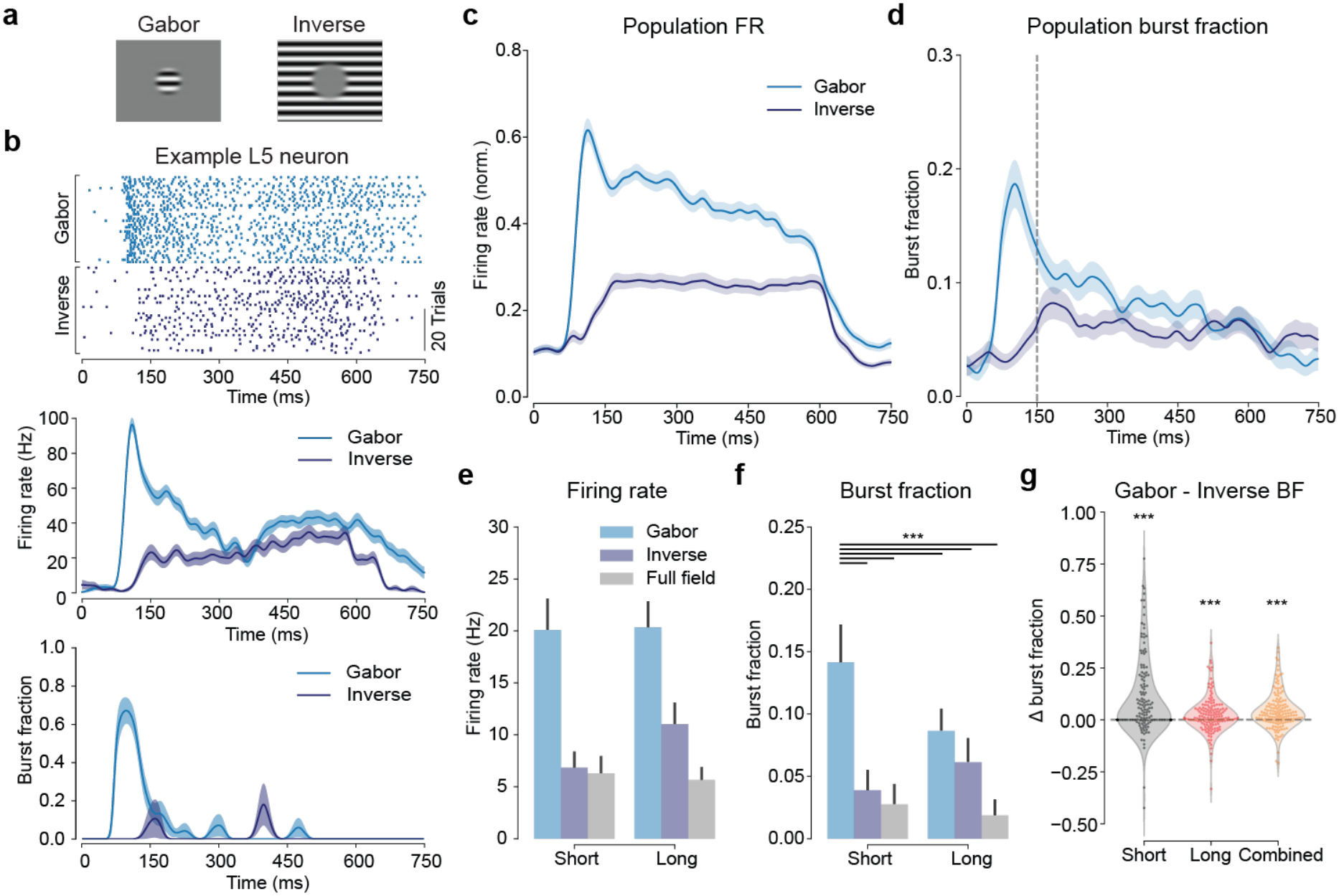
Inverse stimuli do not preferentially recruit burst firing. **a.** Gabor and inverse stimuli centered on the classical receptive field of each neuron (see Methods). **b.** Example responses of an L5 pyramidal neuron to Gabor and inverse stimuli. Top and middle: raster plots and PSTHs. Bottom: burst fraction. **c.** Population firing rate (n = 153 neurons, 7 mice). **d.** Population burst fraction for the neurons in c. **e.** Firing rate in response to Gabor, inverse, and full-field stimuli during short- (50–150 ms) and long-latency (150–500 ms) response windows. **f.** Burst fraction for the same stimulus conditions and response windows as in e (two-sided paired Wilcoxon signed-rank tests, short-latency Gabor versus all other conditions, P < 0.0001). **g.** Within-neuron differences in burst fraction between Gabor and inverse stimuli during the short, long, and combined response windows (two-sided paired Wilcoxon signed-rank tests with Bonferroni correction, P < 0.001 for all three windows).

We then asked whether inverse stimuli drive an increased fraction of burst spikes compared to classical RF stimuli. They did not. Inverse stimuli failed to evoke a larger burst fraction than Gabor stimuli even when analysis was restricted to the delayed component of the visual response, when inverse stimuli would have a more appreciable relative effect compared to Gabor stimuli (Fig. 3d-g). Instead, the highest burst fraction was consistently observed during the early response to Gabor stimuli (Fig. 3d,f,g). This preferential recruitment of burst firing during the early Gabor response was robust across burst definitions (Extended Data Fig. 5f). Thus, although inverse stimuli were known to drive strong extra-classical responses in V1, they did not preferentially enhance burst output relative to feedforward visual stimulation.

Because arousal and movement can strongly modulate cortical activity, we repeated these analyses while controlling for orofacial movement and pupil motion (Stringer et al., 2019; Avitan and Stringer, 2022). The preferential recruitment of burst firing by Gabor stimuli was also present in trials without whisking or pupil motion (Extended Data Fig. 7e–j). Together, these results show that feedback-dependent inverse responses do not preferentially recruit burst output under these conditions.

### Prior contextual stimuli do not amplify subsequent burst firing

We next sought to discern whether feedback-related input establishes a sustained state that facilitates burst recruitment by subsequent bottom-up drive. To test this possibility, we presented retinotopically aligned stimulus sequences in which a Gabor stimulus followed an inverse stimulus centered on the same RF location, and vice versa (Extended Data Fig. 8a,b). As control conditions, we compared these responses to those in which a Gabor stimulus followed a full-field grating or gray screen, and in which an inverse stimulus followed gray screen.

If inverse stimulation facilitates burst recruitment by subsequent classical sensory drive, then a Gabor preceded by an inverse stimulus should evoke a larger burst fraction than the same Gabor preceded by gray screen or full-field stimulation. However, inverse stimulation did not enhance Gabor-evoked burst fraction relative to either control condition (n = 130 neurons, 4 mice; Extended Data Fig. 8c–f). Likewise, there was no increase in burst fraction when inverse stimuli were preceded by RF-aligned Gabor stimuli compared to gray screen (Extended Data Fig. 8g,h). Thus, prior inverse stimulation did not facilitate subsequent burst recruitment by classical sensory input under the conditions tested. These results argue against a sustained contextual priming mechanism, without excluding apical-somatic coincidence on the shorter timescale associated with classical BAC firing.

### Burst firing persists during apical tuft inhibition

We next tested the central causal prediction of the apical integration model: if burst firing in awake cortex depends predominantly on apical tuft input, then selective suppression of tuft activity should preferentially suppress burst output relative to overall firing. We therefore used two complementary optogenetic approaches designed to suppress apical dendritic excitability or recruit L1-mediated inhibition during visual stimulation.

We first applied surface illumination to a semi-sparse population of L5 pyramidal neurons expressing eNpHR3.0 (Rbp4-Cre; Fig. 4a). Because light intensity decays non-linearly with cortical depth, low-power surface illumination preferentially suppresses excitability in distal apical tufts relative to the soma (Ranganathan et al., 2018). We used post-hoc confocal microscopy to confirm co-localization of L5 opsin expression and Neuropixels probes. We tested two laser power titrations with increasing levels of firing rate inhibition (Fig. 4b; Extended Data Fig. 9a), but neither significantly reduced burst fraction (Fig. 4c). Thus, preferential suppression of the apical tuft did not selectively diminish burst output.

**Figure 4.**
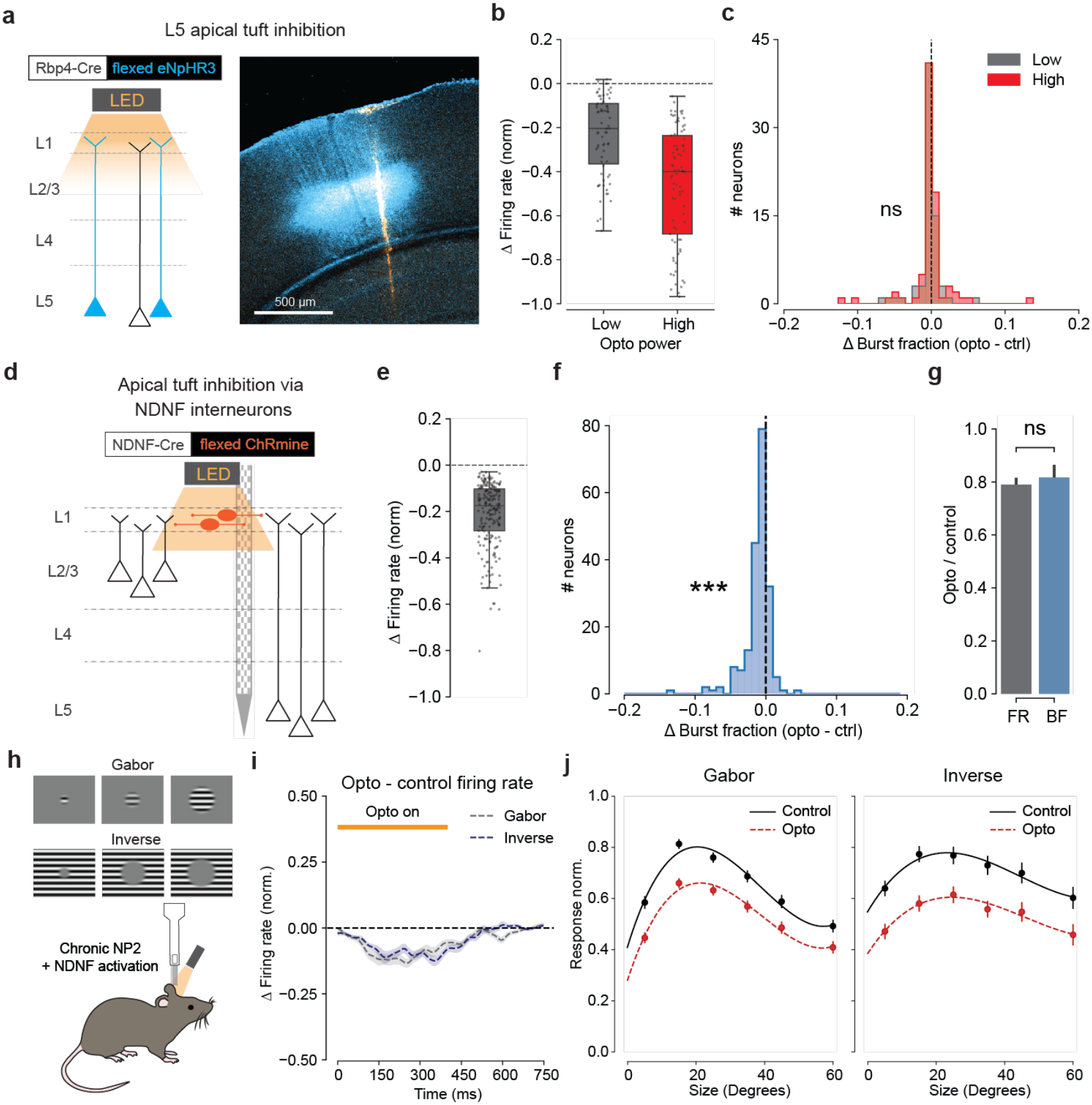
Optogenetic inhibition of apical dendrites. **a.** Experimental design for L5 inhibition experiments. eNpHR3.0 was expressed in a subset of L5 pyramidal neurons using Rbp4-Cre mice. Example histology shows colocalization of the recording electrode and viral expression in L5 (scale bar, 500 µm). **b.** Normalized change in firing rate during eNpHR3.0-mediated inhibition at two illumination powers (low, n = 71 neurons, 6 mice; high, n = 81 neurons, 7 mice; Wilcoxon signed-rank tests with Bonferroni correction: low, P = 9.72 × 10⁻¹³; high, P = 2.15 × 10⁻¹⁵). **c.** Distribution of changes in burst fraction (opto − control) at both illumination powers (Wilcoxon signed-rank tests with Bonferroni correction: low, P = 1.0; high, P = 1.0). **d.** Experimental design for NDNF IN-mediated dendritic inhibition. ChRmine was expressed in L1 NDNF INs using NDNF-Cre mice. **e.** Normalized change in firing rate during NDNF IN activation (n = 197 neurons, 3 mice; Wilcoxon signed-rank test with Bonferroni correction, P = 1.78 × 10⁻³³). **f.** As in c, but for NDNF IN activation (Wilcoxon signed-rank test with Bonferroni correction, P = 1.50 × 10⁻²⁹). **g.** Firing rate and burst fraction during NDNF IN activation relative to their respective control values (two-sided paired Wilcoxon signed-rank test, P = 0.59). **h.** Experimental design for presentation of RF-centered Gabor and inverse stimuli of varying sizes during interleaved control and NDNF activation trials. **i.** Normalized change in population firing rate during NDNF IN activation for Gabor and inverse stimuli (n = 127 Gabor-tuned neurons, 52 inverse-tuned neurons). The horizontal bar indicates the duration of optogenetic stimulation. **j.** Population responses to RF-centered Gabor (left) and inverse (right) stimuli of varying sizes during control and NDNF activation trials. Control trials were interleaved trials without optogenetic illumination.

As a complementary manipulation, we also inhibited apical tuft activity through activation of layer 1 neuron-derived neurotrophic factor positive interneurons (NDNF INs; Fig. 4d). NDNF INs are localized to L1 and inhibit the apical tuft dendrites of both L2/3 and L5 pyramidal neurons (Cohen-Kashi Malina et al., 2021; Hartung et al., 2024). We expressed ChRmine in NDNF INs and recorded visually evoked activity with Neuropixels 2.0 probes while presenting the same stimulus battery used above. Activation of NDNF INs only slightly reduced burst fraction across the population; this effect was not greater than the accompanying decrease in firing rate (n = 197 neurons, 3 mice; Fig. 4e-g; Extended Data Fig. 9b).

Together, these experiments demonstrated that substantial sensory-evoked burst output persisted during optogenetic perturbations of apical/L1 activity. Although both manipulations suppressed neuronal firing, neither produced the strong preferential suppression of bursting expected from a predominant dependence on apical coincidence detection. These findings provide causal evidence that the mechanisms recruited during sensory stimulation can generate substantial burst output despite inhibition of apical/L1 circuits.

### Inverse tuning persists during apical dendritic perturbation

Although apical perturbations had only modest effects on burst generation overall, it remained possible that apical tuft activity could contribute selectively to feedback-enriched inverse responses. We therefore asked whether NDNF-mediated L1 inhibition preferentially altered inverse tuning.

To assess the effect of apical tuft inhibition on inverse tuning, we presented Gabor and inverse stimuli of varying sizes while activating NDNF-interneurons (Fig. 4h). Optogenetic stimulation was initiated at visual stimulus onset and continued for 400 ms, overlapping with both the initial Gabor response and the delayed inverse response. We found no difference in the magnitude or time course of firing-rate suppression between Gabor and inverse stimuli (Fig. 4i), indicating that L1 inhibition did not preferentially disrupt feedback-driven responses. Finally, we examined size tuning for both Gabor and inverse stimuli. Previous work has shown that inhibition of higher visual areas preferentially disrupts inverse, but not Gabor, size tuning (Keller et al., 2020). In contrast, NDNF-mediated inhibition produced a largely uniform decrease in response amplitude and did not abolish size tuning for either stimulus class (Fig. 4j).

These results argue that inverse tuning in our dataset is not selectively mediated by apical tuft input and/or activity. This suggests that the preferential recruitment of apical dendritic events by inverse stimuli does not correspond to their necessity for generating inverse responses at the soma. Together with the persistence of burst output during apical/L1 perturbation, these observations challenge an obligatory relationship between feedback-associated apical dendritic activity and burst generation.

### Burst spikes exhibit V_m_ dynamics consistent with input slope

Our extracellular and optogenetic results argue against a dominant role for apical tuft input in burst generation. We therefore asked whether burst spikes instead exhibit somatic membrane potential (V_m_) dynamics consistent with strong, rapid perisomatic synaptic drive (Kepecs et al., 2002). To do so, we performed in vivo whole-cell patch-clamp recordings in L5 pyramidal neurons in awake mouse V1 (Fig. 5a,b). Due to the limited recording duration for in vivo whole-cell approaches, we presented 6 to 10 s movie clips interleaved by a jittered 3 to 5 s gray screen to provide robust visual drive without requiring time-intensive receptive field mapping.

**Figure 5.**
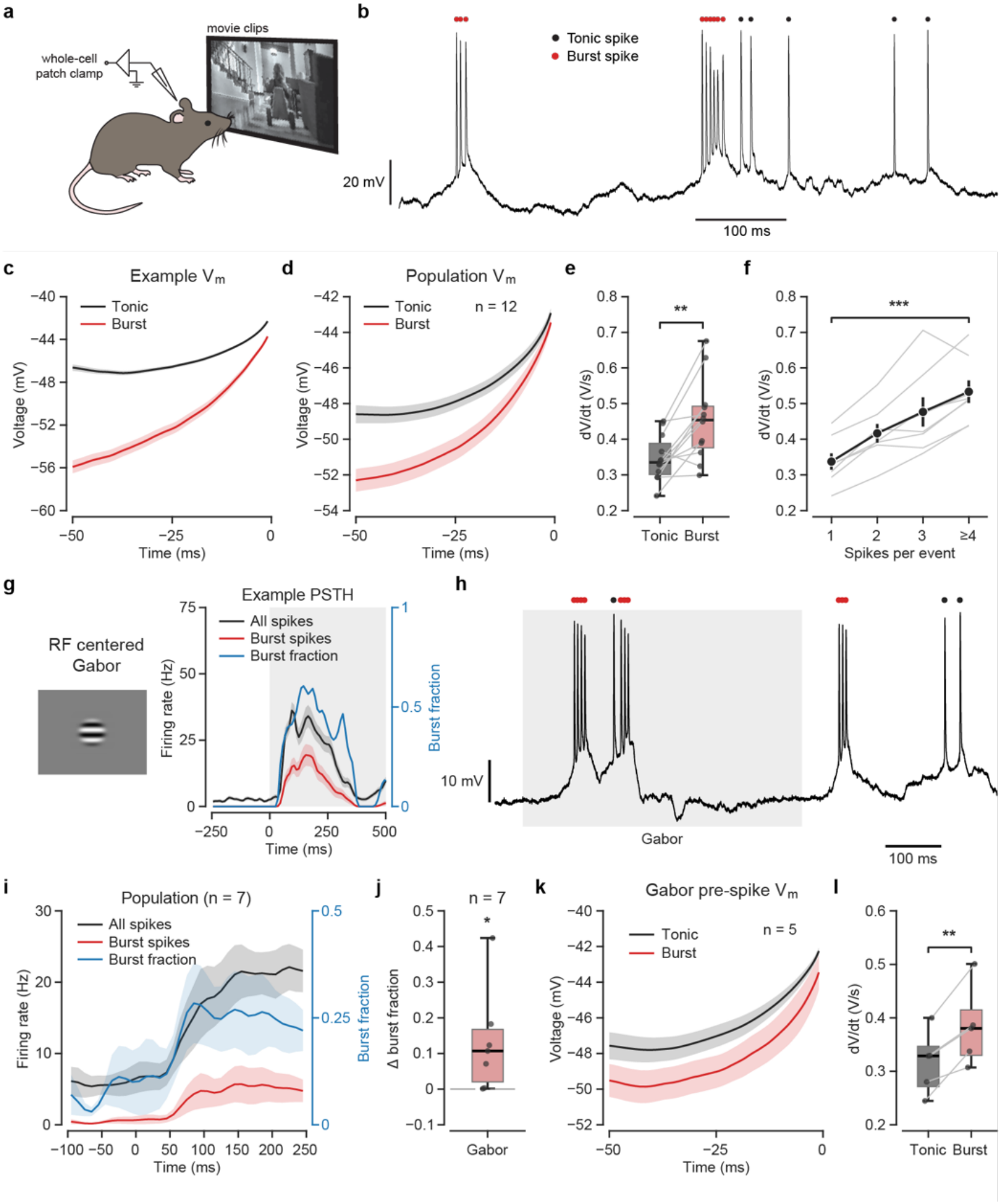
**Burst spikes are preceded by V_m_ dynamics consistent with rapid bottom-up drive**. **a.** Experimental design. Whole-cell patch-clamp recordings were obtained from L5 neurons in awake mouse V1 during presentation of naturalistic movies interleaved with a gray screen. **b.** Example membrane potential (V_m_) trace from an L5 neuron. Black and red dots indicate tonic and burst spikes, respectively. **c.** Mean pre-spike V_m_ for tonic spikes and burst onsets (first spike only) for the neuron in b. **d.** Population mean pre-spike V_m_ for tonic spikes and burst onsets (n = 12 neurons). **e.** Mean pre-spike dV/dt for tonic spikes and burst onsets, measured between 15 and 1.5 ms before the action potential peak (n = 12 neurons; two-sided paired t-test, P = 0.0019). **f.** Pre-spike dV/dt as a function of the number of spikes per event (n = 8 neurons; Friedman test, P = 1.1 × 10⁻⁴). Gray lines indicate individual neurons; black indicates the population mean ± s.e.m. **g.** Left: RF-centered Gabor stimulus. Right: mean firing rate (black), burst spike rate (red), and burst fraction (blue) of an example neuron during Gabor stimulation. **h.** Example V_m_ trace from the neuron in g during Gabor presentation. Gray shading in g and h indicates stimulus presentation. **i.** Population mean firing rate, burst spike rate, and burst fraction during RF-centered Gabor stimulation (n = 7 neurons). **j.** Within-neuron changes in burst fraction during Gabor stimulation relative to the interstimulus interval (n = 7 neurons; two-sided exact sign-flip permutation test, P = 0.016). **k.** Population mean pre-spike V_m_ for tonic spikes and burst onsets occurring during Gabor stimulation (n = 5 neurons). **l.** As in e, but for Gabor-evoked events (n = 5 neurons; two-sided paired t-test, P = 0.0087). Shading represents s.e.m. Boxplots indicate the median and interquartile range.

To compare membrane potential dynamics preceding independent spiking events, we restricted our analyses to tonic spikes and burst onsets preceded by at least 50 ms of silence. Compared with tonic spikes, bursts were preceded by a steeper depolarizing trajectory immediately before spike initiation (Fig. 5c,d). Across the population, the mean pre-spike dV/dt was significantly higher for bursts than for tonic spikes (n = 12 neurons; P = 0.0019; Fig. 5e). This difference persisted when we increased the required period of silence to 300 ms (n = 9 neurons; P = 0.0043; Extended Data Fig. 10), indicating that the difference could not be explained by the inclusion of tonic spikes occurring shortly after bursts.

We next asked whether the slope of pre-spike depolarization was related to burst length, as predicted by input slope-sensitive mechanisms of burst generation (Kepecs et al., 2002; Miko et al., 2025). For this analysis, we expanded our burst criteria to include short doublets (pairs of spikes with <10 ms ISI) and computed the same pre-spike V_m_ metrics. We found that pre-spike dV/dt increased with the number of spikes per event (n = 8 neurons; P = 1.1 × 10⁻⁴; Fig. 5f).

To determine whether these membrane potential dynamics also preceded bursts recruited by classical visual drive, we performed additional whole-cell recordings during Gabor stimulation (Fig. 5g,h). We restricted our analysis of visually evoked bursting to RF-tuned neurons with at least ten burst events across the stimulus and interstimulus periods (n = 7 neurons; see Methods). Consistent with our extracellular recordings, Gabor stimulation significantly increased burst fraction across the population (mean increase of 0.130 ± 0.055 s.e.m., P = 0.016; Fig. 5i,j), with five of seven neurons individually significant (95% confidence interval by bootstrap). We next examined pre-spike membrane potential dynamics in these neurons. As in our movie recordings, bursts occurring during Gabor stimulation were preceded by a more hyperpolarized V_m_ and a significantly steeper depolarizing trajectory than isolated tonic spikes (n = 5 neurons; P = 0.0087; Fig. 5k,l).

Together, these results demonstrate that bursts are preceded by distinct subthreshold somatic voltage trajectories characterized by hyperpolarization followed by rapid depolarization. These dynamics are consistent with a mechanism in which bursts are recruited by strong and rapidly rising depolarizing drive (Kepecs et al., 2002; Miko et al., 2025).

## Discussion

Here, we provide the first direct in vivo characterization of cortical burst firing under conditions that differentially recruit bottom-up and top-down visual drive. Our results demonstrate that high frequency burst spiking can be reliably recovered from extracellular recordings in awake mouse V1, and that these bursts are strongly driven by bottom-up excitation rather than by selective recruitment through top-down apical input. This conclusion contrasts with the dominant two-compartment framework derived from ex vivo and computational studies, in which bursts are thought to reflect the conjunction of top-down inputs and perisomatic excitation, providing a distinct output mode for contextual or feedback-related information (Larkum et al., 1999; Larkum, 2013; Major et al., 2013; Shai et al., 2015; Manita et al., 2015; Greedy et al., 2022). Our data are more consistent with a general excitability-based mechanism rather than with a selective dependence on feedback-driven apical input for burst firing.

Our extracellular and optogenetic experiments provide several independent lines of evidence supporting this conclusion. First, bursts were observed across cortical layers, indicating that they are not restricted to L5 pyramidal neurons, which have the largest apical dendritic arbors and the strongest dendritic nonlinearities. Second, bursts were concentrated in the earliest phase of the response to classical visual stimuli, with burst fraction rising earlier than overall firing rate in a majority of burst-responsive neurons. This early recruitment could not be explained by the accompanying increase in firing rate alone and was robust to alternative definitions of burst firing. Moreover, burst spikes exhibited classical ON and OFF receptive fields with spatial tuning remarkably similar to that of tonic spikes, and their tuning latencies were consistent with the rapid arrival of feedforward visual input to V1. This early recruitment contrasts with the expectation that bursts reflect feedback or contextual signals, which are typically delayed, and suggests instead that burst firing is closely tied to the initial feedforward drive. To our knowledge, such early burst dynamics in awake cortex have not been systematically described, and may have been overlooked in prior studies that did not explicitly quantify burst timing relative to stimulus onset. Third, optogenetically reducing apical tuft excitability had little effect on burst fraction despite suppressing overall firing, providing causal evidence that apical input is not required for burst generation under these conditions. Together, these findings challenge the prevailing view that bursts primarily reflect feedback-driven dendritic integration, and instead demonstrate that rapid sensory-evoked bursting can be robustly recruited without preferential apical dendritic engagement.

Our whole-cell patch-clamp data provide further insight into the mechanisms underlying sensory-evoked burst firing. Relative to tonic spikes, bursts were consistently preceded by a steeper depolarizing trajectory immediately before spike initiation, consistent with strong and rapidly rising perisomatic excitation. These differences persisted when analyses were restricted to isolated spiking events and were also observed during RF-centered Gabor stimulation. Moreover, pre-spike depolarization became steeper with increasing burst length, consistent with theoretical models in which burst length encodes the input slope (Kepecs et al., 2002). Such voltage dynamics could arise through several mechanisms, including regenerative dendritic events such as basal dendritic NMDA spikes, or interactions between intrinsic voltage-dependent conductances (Mainen and Sejnowski, 1996; Polsky et al., 2009). While somatic membrane potential dynamics alone cannot reveal the subcellular origin of synaptic drive, together with our extracellular and optogenetic results, these observations support a mechanism in which strong, rapidly rising bottom-up excitation robustly recruits burst firing.

Our results suggest that bursts may convey information about the dynamics of bottom-up inputs rather than serving as a privileged output mode for top-down signals. Feedforward-driven bursts may serve to signal the onset of salient bottom-up drive and enhance its impact on downstream neurons. Such a mechanism could be particularly relevant during active sensing (Xu et al., 2012), where rapid, self-generated movements could coordinate strong feedforward input. Consistent with this idea, burst fractions are notably high in primate V1, where a substantial subset of neurons exhibit strong burst propensity (Onorato et al., 2020) and where vision is dominated by frequent saccadic sampling.

The comparison between classical and inverse stimuli provides an important test of the relationship between active apical dendritic processing and burst output. Previous studies demonstrated that inverse stimuli recruit delayed feedback-dependent responses (Keller et al., 2020) and preferentially evoke local active apical dendritic events (Fişek et al., 2023). We therefore expected inverse stimulation to preferentially enhance bursting if these dendritic mechanisms predominantly drive burst output. Contrary to this prediction, inverse stimulation did not increase burst fraction relative to classical RF-centered stimulation. Moreover, apical/L1 perturbation did not preferentially disrupt inverse tuning, suggesting that the preferential recruitment of local apical dendritic events is not required for generating the inverse response. The feedback signals contributing to inverse tuning may instead be conveyed through non-L1 pathways: previous studies have shown that cortico-cortical feedback in V1 substantially innervates deeper layers and targets perisomatic compartments (Marques et al., 2018; Shen et al., 2022; Young et al., 2021). Together, these results distinguish the engagement of active apical dendritic processing from its contribution to somatic output and place important constraints on models linking contextual feedback, apical dendritic integration, and bursting.

We caution that our results should not be taken to imply that apical dendrites are unimportant for cortical processing. Considerable evidence indicates that apical dendrites support nonlinear integration, state-dependent modulation, and plasticity, and that feedback projections shape contextual tuning and perception (Banerjee et al., 2020; Francioni et al., 2025; Gilbert and Li, 2013; Grienberger and Magee, 2022; Manita et al., 2015; Ranganathan et al., 2018; Takahashi et al., 2016; Xu et al., 2012). Our findings instead suggest that these functions are largely dissociable from burst spike generation under the conditions we tested (i.e. passive visual processing). One possibility is that top-down inputs to apical dendrites primarily modulate gain, learning, or local dendritic computations without directly serving as the main trigger for burst output. Another is that feedback-driven bursting becomes more prominent under behavioral conditions not examined here, such as active learning, multisensory integration, or task-dependent contextual inference. Our finding that high-frequency bursts can be reliably extracted from high-density silicon probe recordings suggests that similar methodologies could be applied to test these hypotheses, and establishes a framework for interrogating bursts across both new and existing large-scale extracellular recordings.

Collectively, our findings demonstrate that bottom-up sensory drive robustly recruits cortical burst firing in awake mouse V1. The rapid recruitment of bursts by classical visual stimuli, their persistence during apical dendritic perturbations, and their association with steep somatic depolarization support a prominent role for rapidly rising feedforward drive in burst generation. These results establish an important constraint for models that assign distinct signaling or learning functions to bursts based on their presumed dendritic origin. While apical mechanisms may make additional contributions under different sensory or behavioral conditions, theories of burst-dependent cortical computation must account for the robust recruitment of bursting by classical sensory drive in awake V1. These bursts may function to selectively amplify salient sensory input, while remaining compatible with additional contributions from top-down signals. Our work thus provides novel biological insight and constraints for understanding bursting-mediated computation in the cortex.

## Methods

### Animals

All experiments were compliant with guidance and regulation from the NIH and the Massachusetts Institute of Technology Committee on Animal Care. We used C57Bl6 mice for acute Neuropixel 1.0, chronic Neuropixel 2.0, and in vivo patch experiments (n=7, n=4, and n=38 mice, respectively, from institutional colony), Rbp4-Cre heterozygous mice for all acute Neuropixel 1.0 experiments with L5 optogenetic inactivation (n=7 mice, from institutional colony), and NDNF-Cre homo/heterozygous for all chronic Neuropixel 2.0 experiments with NDNF interneuron mediated suppression of L1 (n=3 mice, The Jackson Laboratory). Male and female mice were used for all experiments, and were 8-12 weeks of age at the beginning of experiments. All mice were maintained on a 12-hour light/dark cycle in a temperature (20-22.5°C) and humidity-controlled (30-70%) room with ad libitum food and water access.

### Surgery

Mice were anesthetized using 2-4% isoflurane in 1 L/h 95% oxygen and subsequently maintained using 1-2% isoflurane over the course of the surgery. Following anesthetization, mice were placed on a closed-loop heating pad to maintain physiological body temperature, and eye ointment (Bepanthen, Bayer) was applied to prevent the eyes from drying. We delivered Dexamethasone (4 mg/kg) and Buprenorphine (extended release, 0.5 mg/kg) subcutaneously to provide post-surgical analgesia. The scalp was first shaved using hair clippers, and then remaining hairs were removed using a depilatory cream (Nair). The position of the head was leveled along the anterior-posterior (AP) and mediolateral (ML) axes. The exposed skin and surrounding area were cleaned using alternating passes of iodine solution and ethanol, and the skin over the skull was excised. The exposed skull plate was then cleared of connective tissue. For extracellular electrophysiology, we marked the target location over left monocular V1 (3.6 mm AP, 2.7 mm ML from bregma). For in vivo patch clamp experiments, the medial (1.5 mm) and lateral (3.5 mm) bounds of left V1 were marked. The skull sutures were stabilized using cyanoacrylate glue, and additional surgical procedures were performed for acute and chronic electrophysiology experiments as follows.

### Acute surgery

For acute recordings without optogenetic perturbations, a custom metal headplate was fixed to the skull using clear dental cement (C&B Metabond, Parkell), and mice were transferred to post-operative care. For L5 inhibition experiments in Rbp4-Cre mice, a small burr hole (200 to 300 µm in diameter) was made at the target site, and a glass pipette containing pAAV-hSyn-eNpHR 3.0-EYFP (Addgene, catalog # 26972-AAV5) at a dilution of 1x10^12^ vg/ml was lowered to 575 µm below the cortical surface. We waited at least 5 minutes for the pipette to settle , and then pressure injected 100 nL of virus at a rate of 20 nL/min. The virus was allowed to diffuse for at least 5 minutes following completion of the injection before the pipette was removed. The burr hole was covered using a clear dental cement (Ivoclar Vivadent Tetric EvoFlow), and a custom metal headplate was then fixed to the skull using opaque cement (C&B Metabond, Parkell). Mice were subcutaneously injected with up to 25 mL/kg of Ringer’s solution at the end of the procedure. Recordings were performed 4-6 weeks post-surgery. Prior to recording, we habituated mice to human handling and head fixation on a treadmill for at least 3 consecutive days, and progressively increased head fixation duration up to 45 minutes.

On the day of recording, we performed a short second surgery to expose the cortex. Mice were induced at 2% isoflurane, and maintained at 1-2% isoflurane for the approximately 30 min of this surgery. Body temperature was maintained using a heating pad as described above, and a protective eye ointment was applied immediately following anesthetization (Bepanthen, Bayer). We removed the clear cement over the target recording site, and performed either a burr hole or small craniotomy (ø ∼0.3 mm) to expose the cortical surface.

For acute Neuropixels recordings, the dura was left intact. A small circular well was made with dental cement surrounding the exposed cortex, and filled with a mixture of low melting point agarose (Durand et al., 2023), followed by a layer of silicon elastiomer (Kwik-Cast, WPI). We applied thin strips of dental cement over the well to provide additional mechanical protection. Mice were subcutaneously injected with Ringer’s solution to maintain hydration, then removed from anesthesia and allowed to recover in a heated cage for 3-4 hours before recordings.

For in vivo patch clamp experiments, a durotomy was performed. The exposed brain was covered with the same low-melting point agarose mixture, followed by a ø 3 mm glass window and a layer of silicon elastiomer (Kwik-Cast, WPI). Animals were allowed to recover in a heated cage for at least 60 minutes before being transferred to the experimental rig.

### Chronic surgery

For chronic Neuropixel implants, we drilled a 2.0 mm craniotomy centered over the same V1 target location described above (3.6 mm AP, 2.7 mm ML from bregma). The dura was left intact, and surgical foam (Surgifoam) was used to maintain cortical hydration. We drilled a small burr hole over the cerebellum of the opposite hemisphere, and implanted a sharpened silver wire for grounding. A custom-printed plastic base plate was affixed to the skull using dental cement (Ivoclar Vivadent Tetric EvoFlow). We then centered a custom-fabricated Microdrive with a Neuropixel 2.0 probe over the V1 target site. The four shanks of the probe were angled at a 45°angle relative to the midline. Small adjustments in the angle and placement of the four shanks (±100 µm AP, ML) were made to avoid blood vessels. To accommodate for these adjustments to the four-shank placement, we positioned the probe before performing viral injections for optogenetic experiments to ensure maximal co-localization between the injection and recording sites. For these experiments, we took reference images of each shank at the cortical surface. We then removed the probe, and used a glass pipette to inject 100 nL of pAAV-nEF-Con/Foff 2.0ChRmine-oScarlet (Addgene, catalog # 137161-AAV8) at each of the four electrode shank positions. Injections were performed at a depth of 175 µm below the cortical surface, and injected at a rate of 20 nL/min. To prevent backflow, we waited at least 5 minutes before and after each injection. We then repositioned the probe microdrive to the same location, and performed the same implant procedure for NDNF-Cre and BL6 mice. Probes were inserted to a depth of 3.5-4 mm at a speed of 10 µm/s using a programmable micromanipulator (Scientifica). Following probe insertion, we attached the microdrive to the skull using dental cement, and filled the craniotomy using Dura-gel (Cambridge NeuroTech). The implanted ground wire was soldered to the previously prepared grounding/reference wire on the Neuropixel probe. We installed an electrically shielded cage to the base plate, and used a self-adhesive bandage to enclose the implant. The design of the cage and base plate system was adapted from (Vöröslakos et al., 2021). We delivered multiple injections of Ringers solution (2-3 deliveries) subcutaneously over the course of the surgery to maintain hydration, up to a final dose of 25 mL/kg. Mice were allowed to recover for at least three days post-operation, and were habituated to human handling and head fixation for at least 3 days prior to the beginning of experiments.

### Silicon probe preparation

To minimize damage to cortical tissue during probe insertion, we sharpened all Neuropixel probes (1.0 and 2.0) using a custom-built sharpening device, following a publicly available protocol (https://github.com/billkarsh/SpikeGLX/blob/ghpages/Support/NPixsharpening.docx). We soldered a silver ground wire to the ground and reference pins for all probes. Probes were coated in either DiI or DiO lipophilic dyes (Invitrogen, ThermoFisher) immediately prior to insertion or implantation to allow for histological reconstruction of the recording site. Acute recordings were performed using Neuropixel 1.0 probes. Following each acute recording, probes were soaked in overnight in 1% Terg-a-zyme (Sigma-Aldrich) and then rinsed with DiI water and sterilized in ethanol. We used Neuropixels 2.0 probes for all chronic recording experiments, and attached them to recoverable, custom-fabricated metal microdrives (Vöröslakos et al., 2021). To clean probes recovered from chronic implants, we soaked the electrode shanks in alternating baths of 1% Terg-a-zyme, Dowsil DS-2025 (Dow-Corning), and isopropyl alcohol.

### Acute Neuropixel recordings

Acute electrophysiological recordings were performed at least 3-4 hours after the burr hole surgery and after mice exhibited full motor recovery and self-groomed to remove the protective eye cream. We first head fixed the mice and removed the protective layers of dental cement and Kwik-cast. We then filled the well over the recording site was with saline, and placed a chlorided silver wire into the bath and connected the ground and reference sites of the Neuropixel probe. A micromanipulator (Luigs & Neumann) was used to position a Neuropixel 1.0 probe at the burr hole site. We adjusted the angle of the probe in order to approximate a normal insertion relative to the cortical surface. For optogenetic experiments, we used a second micromanipulator to position an optical fiber directly above the cortical surface before probe insertion. The probe was then advanced at 1.5 µm/s until the cortical depth was spanned (1500 µm), and then allowed to settle for 15 minutes before the beginning of recording. Data acquisition was performed using a National Instruments system (PXIe-1071) and bandpass filtered into AP and LFP bands (0.3-10 kHz and 0.5-500 Hz, respectively) through SpikeGLX. AP and LFP band data were collected at 30 kHz and 2.5 kHz, respectively. At the end of each session, we slowly withdrew the electrode at the same speed as insertion (1.5 µm/s) and covered the recording sites with Kwik-cast before preparing the animal for histology.

### Chronic Neuropixel recordings

On each day of chronic recording, mice were head fixed and the implant covering was removed. For optogenetic experiments in NDNF-Cre mice, we used a micromanipulator to position an optical fiber over the craniotomy site and wrapped the entire implant with opaque tape in order to minimize light leakage. The recording headstage was then attached, and a custom channel map was loaded for each animal. We sampled uniformly across all four shanks, resulting in 96 channels spanning 720 µm of contiguous cortical depth per shank. Due to constraints in the flexibility of channel selection, we biased channel selection to maximize coverage of cortical layers 1-5. Spiking and LFP data were acquired in the same data stream at 30 kHz using a National Instruments system (PXIe-1083) and bandpass filtered (0.5 Hz -10 kHz) through SpikeGLX. At the end of each recording session, we removed the headstage and replaced the implant covering. We recorded from individual mice for up to two months after probe implantation, and recovered the probes before histology.

### In vivo patch clamp recordings

Whole-cell recordings were performed in awake, head-fixed mice following the procedures described in (Yaeger et al., 2025). Borosilicate patch electrodes (5-8 MΩ; WPI) were filled with a solution containing (in mM): 134 potassium gluconate, 6 KCl, 10 HEPES, 4 NaCl, 4 Mg_2_ATP, 0.3 NaGTP, and 14 phosphocreatine di(tris). 0.08-0.12% biocytin was added in a subset of experiments for histological reconstruction.

Immediately before recording, the protective layers over the brain were removed and the recording well was filled with an isotonic cortex buffer containing: 125 NaCl, 5 KCl, 10 glucose, 10 HEPES, 2 CaCl_2_, and 2 MgCl_2_. Patch electrodes were positioned at an azimuth of 46-48° using a micromanipulator (Luigs & Neumann) to minimize damage to apical dendritic arbors. Electrodes were zeroed at the cortical surface and advanced at 2 µm/s, starting at 55-65 kPa of pressure and steadily reduced to 15-20 kPa after reaching a depth of 100 µm. The pressure was further reduced to 1.8-2.5 kPa after reaching a target depth of 650 µm.

Putative neurons were identified by characteristic increases in electrode resistance. Gigaohm seals were formed in voltage clamp, and capacitive currents were neutralized before break-in. After establishing the whole-cell configuration, the amplifier (BVC-700A, Dagan Corporation) was switched to current clamp and bridge balance was corrected. The interquartile range of access resistances across recordings was 46.81–99.75 MΩ. We did not correct the liquid junction potential.

All data was low pass filtered at 10 kHz, collected on a BNC-2110 terminal block (National Instruments), digitized at 20 kHz (PCIe-6374, National Instruments), and recorded on a modified version of WaveSurfer 0.986 (Howard Hughes Medical Institute).

### Optogenetics

We controlled light delivery for optogenetic perturbations using a Cyclops LED driver (OpenEphys, Catalog# OEPS-6602) triggered by an external Arduino signal. The Cyclops driver was connected to a fiber-coupled LED, which terminated in a 400 µm optical fiber positioned above the cortical surface. We used a 595 nm LED (8.7 mW, 1000 mA, ThorLabs catalog # M595F2) to provide excitation for ChRmine experiments and eNpHR3.0 experiments. Titrations in light intensity were programmed through the Cyclops library (Newman et al., 2015). Light delivery was initiated at the onset of visual stimuli, and was performed for a fixed duration (400 or 500 ms) with a square wave profile. For direct L5 pyramidal neuron inhibition experiments (eNpHR3.0), we activated the LED for the entire duration of the visual stimuli (500 ms), and for NDNF interneuron activation experiments (ChRmine) we reduced the optogenetic perturbation to 400 ms to account for the long timescale of NDNF mediated inhibition (Cohen-Kashi Malina et al., 2021).

### Visual stimulation

Custom scripts were written using Psychtoolbox-3 (Brainard, 1997) and Psychopy (Peirce et al., 2019). Visual stimuli for extracellular experiments were presented on an LED-backlit LCD monitor with a refresh rate of 60 Hz, at a distance of 15 cm to the right eye (approximately 135° x 75° coverage of visual space). For in vivo patch clamp experiments, a slightly smaller monitor (Dell G2724) was placed 14-20 cm from the right eye. We used screen refresh cycles to define presentation time in order to maximize timing accuracy, and sent TTL pulses at the onset of each visual stimuli for post hoc synchronization to the electrophysiological data. All visual stimuli were block randomized.

Our visual stimuli battery for extracellular recordings contained white noise stimuli and three different types of drifting gratings: Gabor stimuli, inverse stimuli, and full field drifting gratings. For the white noise stimuli, we generated a 25 x 15 grid of squares spanning the full screen (5.4 °per square), and randomly sampled the color (black to white) of each square from a uniform distribution. White noise stimuli were presented at approximately 30 Hz (mean frame duration, 33.3 ms), with no inter-trial interval between stimuli. Gabor stimuli consisted of a circular drifting grating patch presented on a full-field gray screen, and inverse stimuli consisted of a full-field drifting grating masked by a circular gray patch. The location of Gabor and inverse stimuli in visual space were defined as the center of their respective circular patches. To mitigate confounds caused by visual edge effects, we used a raised cosine filter to blur the edges of the patches for both classical and extra-classical stimuli. All drifting gratings were sinusoidal (0.04 cycles per degree, 2 Hz temporal frequency) and were presented at 100% contrast (Keller et al., 2020). Unless otherwise specified, grating stimuli were presented for 30 frames (500 ms) and separated by an inter-trial interval of 450-500 ms, during which the screen was held an equiluminant gray. We presented all drifting gratings at the same initial phase (0°, black grating centered at onset) to ensure that all latency analyses were performed across phase-matched conditions. Full field gratings were centered at the center of the screen unless otherwise specified. For optogenetic perturbation experiments, we multiplied the number of trials by the number of laser power titrations, and adjusted the spatial sampling of Gabor and inverse stimuli as necessary. Optogenetic perturbation trials were block randomized (i.e. different light titrations and non-opto control trials were randomly interleaved).

In the first recording session for each chronic mouse, we presented Gabor stimuli tiling the entire screen. The Gabor stimuli (20°visual size) covered an even grid pattern with 15°of separation between the center of each stimuli. We presented 2 different directions per location, and repeated each unique Gabor stimuli for 10-15 trials. We estimated the receptive field of each neuron offline, we used the averaged population RF to reposition the monitor as necessary in subsequent experiments, and to fine-tune the positioning of Gabor and inverse stimuli.

### Gabor vs inverse tuning

For baseline comparisons between Gabor and inverse, we presented Gabor, inverse, and full field stimuli. The Gabor and inverse stimuli were tiled along a square grid of visual locations (15° spacing) centered at the population RF estimated for each mouse. The patch size was identical (20°) for Gabor and inverse stimuli. Each stimuli was presented at 2 different directions (0 and 90°) per location, and each unique stimuli was presented for 15-20 trials.

### Size tuning

To evaluate size tuning, we presented patches of 6 different sizes (5, 15, 25, 35, 45, and 65°). We presented each unique stimuli at 2 different directions, and adjusted the extent of spatial tiling for the Gabor and inverse stimuli to maintain at least 15 trials per stimulus.

### Sequential stimuli

We created three types of sequential stimuli (Gabor->inverse, inverse->Gabor, full field->Gabor) by presenting pairs of drifting grating stimuli with no inter-trial interval. Sequentially delivered Gabor and inverse stimuli (and vice versa) were presented at the same location and had the same patch size (20°), such that the drifting grating and gray portions of the screen were exactly inverted at each transition. For these sequential stimuli, we also matched the ”center” location of each full field grating to their paired Gabor stimuli. All pairs of stimuli were presented with the same direction (0 or 90°), initial phase (0°), and temporal frequency (2 Hz). Each individual stimuli was presented for 500 ms, resulting in an exact phase match (occurring after 1 full cycle of the preceding sinusoidal grating) at the sequential transitions. Each pair of sequential stimuli was followed by an inter-trial gray screen (450-500 ms). We presented 20 trials for each unique configuration.

### Movie stimuli

For in vivo patch clamp experiments, we presented full-field movies consisting of 6 to 10 second clips from the following publicly available films: Inception (2010), Gravity (2013), The Shining (1980), Fantastic Mr. Fox (2009), The Revenant (2015), Birdman (2014), The Protector (1985), and Touch of Evil (1958). Movie clips were contrast normalized and presented in greyscale, and interleaved by a 3 to 5 second gray screen.

### Behavioral monitoring

Mice were awake and free to run on a treadmill during all head-fixed experiments. We recorded locomotion using an optical encoder (E6, US Digital, 2500 cycles per revolution), and facial movements using an infrared camera (Flir Blackfly, Teledyne) trained on the left side of the mouse’s face. Behavioral data was acquired and saved using Bonsai (Lopes and Monteiro, 2021), and synchronized to the neural recording post-hoc via shared TTLs.

### Histology

For chronic Neuropixel experiments, the probe microdrives were recovered before histology. We anesthetized mice with 5% isoflurane, and maintained anesthesia at 1-2%. The implant covering and protective cage were removed, and the silver ground wire connecting the probe to the skull was carefully disconnected using wire clippers. The probe microdrive was affixed to a stereotaxic arm, and then withdrawn from the brain at 2.5 µm/s. Following probe removal, the Dura-gel covering the craniotomy was reinforced using Kwik-Cast, and mice were prepared for histology.

Mice were deeply anesthetized with 5% isoflurane and transcardially perfused with phosphate-buffered saline (PBS) followed by 4% paraformaldehyde (PFA) in PBS. After overnight fixation in 4% PFA, we washed the brains in PBS and took 100 µm thick coronal sections using a floating section vibratome (Leica VT1000s). Slices were mounted and coverslipped in a mounting medium containing DAPI (Vectashield H1500-10, Vector Laboratories). Confocal images were acquired using a Leica TCS SP8 microscope with a 10x objective (NA 0.40).

Image pre-processing and curation was performed using Fiji (Schindelin et al., 2012), and all slices containing probe tracks (identified by fluorescent DiI or DiO tracks) were registered to the Allen Common Coordinate Framework (CCFv3) using SHARP-Track (Shamash et al., 2018). SHARPTrack reconstructions were used to validate the targeting of probes to V1. We used eYFP (co-expressed with eNpHR3.0) and oScarlet (co-expressed with ChRmine) fluorescence to verify that opsin expression was co-localized with the electrode tracks for the apical tuft perturbation experiments.

### Data analysis

#### Spike-sorting

Raw electrophysiological data was time-shifted and common-average referenced using SpikeInterface (Buccino et al., 2020). We performed automated spike sorting using either Kilosort 2.5 or 4 (Pachitariu et al., 2024, 2023). Putative single units were manually curated using Phy 2.0 (Rossant and Harris, 2013) as follows. First, all clusters that were identified by Kilosort as ‘mua’ or ‘noise’, or had a firing rate of < 0.1 Hz, were automatically rejected. Then, we rejected, split, or merged clusters based on the auto and cross correlograms, following the procedures detailed in the Manual Clustering Practical User’s Guide (by S. Lenzi and N. Steinmetz, publicly available https://phy.readthedocs.io/en/latest/sorting_user_guide/).

Because burst spikes exhibit changes in waveform shape and amplitude (Fee et al., 1996; Henze et al., 2000; McCormick et al., 1985), special care was taken to look for erroneously split clusters stemming from single bursting cells. Specifically, we manually inspected the spike time cross-correlograms (CCGs) for all units on adjacent channels (± 20 channels), since similarity scores alone were often insufficient to identify over-split burst events. Candidate merges were assessed for waveform similarity, taking into account the characteristic waveform changes across successive burst spikes, and raw traces were inspected to confirm sequential firing within high-frequency bouts of APs. In cases where over-split bursts were themselves contaminated with additional spiking, as evidenced by refractory period violations, we elected not to manually split or merge those units to minimize the possibility of false positives.

We separated regular spiking (RS) and fast spiking (FS) units based on the peak-to-trough time of each unit’s average waveform. Putative excitatory neurons (RS) were defined as those with a peak-to-trough greater than 0.4 ms, and putative inhibitory neurons (FS) as those with a peak-to-trough less than or equal to 0.4 ms (Barthó et al., 2004; Niell and Stryker, 2008; Sirota et al., 2008). RS and FS units were separated for all analyses.

### Ground-truth assessment of extracellular burst detection

We analyzed publicly available simultaneous juxtacellular and Neuropixels recordings from primary motor and somatosensory cortex of anesthetized rats (Marques-Smith et al., 2018; CRCNS dataset spe-1). We analyzed 21 paired recordings. Recording clocks were aligned using a linear fit to synchronization pulses acquired simultaneously in both recording systems.

Ground-truth spike times were independently determined from the juxtacellular recordings using template matching. Recordings were bandpass filtered between 300 and 3,000 Hz using a third-order Butterworth filter. Up to three waveform templates were generated from high-confidence spike detections exceeding six standard deviations of the noise. Spikes were identified by a normalized template correlation ≥0.80 and a template-fit signal-to-noise ratio (SNR) ≥4, followed by one iteration of template refinement.

Extracellular recordings were preprocessed and spike sorted as described above. To identify the extracellular unit corresponding to each patched neuron, we matched spike times within ±1 ms and selected the unit with the highest coincidence F1 score. We then calculated the Pearson correlation between juxta and extracellular spike counts in 10 ms bins. Six neurons met our inclusion criterion (r > 0.6; observed correlations, 0.81–0.96).

Burst and tonic spikes were classified independently for each recording modality using the same burst definition applied to our primary dataset. Juxta and extracellular spike times were matched one-to-one within ±2 ms. Hit and miss rates were calculated separately for tonic and burst spikes identified in the patch recording. False-positive rates were calculated as the fraction of extracellularly identified tonic or burst spikes without a corresponding patch-recorded spike. Detection rates were additionally calculated as a function of spike position within each burst identified in the juxta recording. All statistical comparisons were performed on paired detection rates across neurons using two-sided Wilcoxon signed-rank tests.

### Layer identification

We used the depth profile of previously reported physiological landmarks to estimate laminar depth (Senzai et al., 2019). We first bandpass filtered the local field potential (LFP) between 0.5-500 Hz and averaged it over visual stimuli presentations. Neuropixel 2.0 data was temporally downsampled to 2.5 kHz to match Neuropixel 1.0. For L4 estimation, we spatially smoothed the LFP (Gaussian kernel, σ = 30 µm) and took its second spatial derivative to estimate the current source density (CSD) (Mitzdorf, 1985). L4 was identified by the prominent short latency current sink (Niell and Stryker, 2008). To identify L5, we band-pass filtered the raw AP band signal between 0.5 and 5000 Hz, and used the Hilbert transform to calculate the analytic amplitude at each channel (MUA power). The channel with the highest MUA power was designated the center of L5 (Oude Lohuis et al., 2024; Senzai et al., 2019). Depth below pia was linearly interpolated between these two physiological landmarks: the earliest stimulus-evoked L4 CSD sink was assigned to -400 µm below the pia and the L5 MUA peak to -600 µm. Putative laminar assignment of each unit was then performed based on the interpolated distance below pia as follows: L2/3 (0-325 µm), L4 (325-475 µm), L5 (475-750 µm), L6 (750-1000 µm).

### Whole cell voltage data

Intracellular voltage data was filtered using a zero-phase 5 kHz second-order low-pass Butterworth filter. To correct for baseline drift, voltage traces were split into discrete 10 second windows. For each window, the average deviation of AP thresholds at or below the fifth percentile (most hyperpolarized 5%) from an expected value of −42 mV was added to the trace. Traces were smoothed using a causal exponential filter with a time constant of 2.5 ms for display only.

We classified burst and tonic spikes using the same ISI and burst-length criteria as for extracellular recordings. To analyze pre-spike membrane potential dynamics, we aligned voltage traces to the action potential peak of each tonic spike or the first spike of each burst. We excluded events preceded by another action potential within 50 ms and repeated the analysis using a 300 ms exclusion window (Extended Data Fig. 10).

For each neuron, we averaged the pre-spike V_m_ separately for tonic spikes and burst onsets. Pre-spike dV/dt was calculated as the difference in mean V_m_ within −15 and −1.5 ms relative to the action potential peak, divided by the intervening time (13.5 ms). Neurons with at least 20 events of each type were included in the movie analysis. For the burst-length analysis, we additionally included doublets (two consecutive spikes with an ISI ≤10 ms) and restricted the analysis to neurons with at least ten events in each of four categories (1, 2, 3, and ≥4 spikes per event).

Classical receptive fields were mapped as for the Neuropixels experiments, but using 250 ms stimuli presentation instead of 500 ms. RF tuning was calculated during the experiment, and then subsequent Gabor presentations were targeted to the RF and presented for 500 ms. Of the 41 neurons for which we performed receptive-field mapping, 19 exhibited significant receptive-field tuning. We included neurons with at least ten burst events across the stimulus and interstimulus periods combined in subsequent analyses (n = 7 neurons). Population-level changes in burst fraction were assessed using an exact two-sided sign-flip permutation test. Confidence intervals for individual neuronal responses were estimated by bootstrapping trials.

For analysis of pre-spike membrane potential dynamics, we selected neurons exhibiting Gabor-evoked burst recruitment. Pre-spike V_m_ and dV/dt were calculated as described above. Tonic spikes were required to be separated from neighboring spikes by at least 50 ms on either side, and burst onsets were required to be preceded by at least 50 ms of silence.

### Burst spike analysis

We defined high-frequency bursts as events with three or more consecutive spikes with ISIs ≤ 10 ms. We classified burst spikes (b) as all events occurring within a burst, and tonic spikes (t) as all events outside a burst. The burst fraction (BF) was defined as the number of burst spikes divided by the total number of spikes (BF = b/(b + t)). For estimating the burst fraction across time, we first calculated smoothed peri-stimulus time histograms (PSTHs) separately for burst and tonic spikes (1 ms binning, Gaussian smoothing with σ = 5-10 ms). The resulting smoothed burst and tonic firing rates were then used to estimate an instantaneous burst fraction similar to above (BF = FR_b_/(FR_b_ + FR_t_)).

To further characterize Gabor-evoked bursting, we additionally calculated burst event rate (number of bursts per second), burst spike rate (number of spikes within bursts per second), mean burst length (number of spikes per burst), and burst probability per trial (fraction of trials containing at least one burst). These metrics and burst fraction were calculated over the full 500 ms stimulus presentation.

To assess the sensitivity of our results to the definition of burst firing, we repeated analyses using alternative burst criteria: at least two consecutive spikes with ISIs ≤10 ms, at least three consecutive spikes with ISIs ≤15 ms, and at least four consecutive spikes with ISIs ≤10 ms (Extended Data Fig. 5). Burst and tonic spikes were reclassified for each burst definition.

### Spike backpropagation

For a subset of recordings, we calculated the spatial spread of action potentials along the vertical axis of the recording electrode. For individual neurons, we extracted AP band (0.5 - 10 kHz) data across all channels triggered on spikes detected at the soma. We averaged these signals separately for burst and tonic spikes, and took the second spatial derivative to remove volume conducted signals. Spike triggered activity at each channel was z-scored against the window directly preceding the spike.

### White noise analysis

For each neuron, we calculated the spike-triggered average (STA) of the white noise stimuli separately for burst, tonic, and all spikes. For this analysis, tonic spikes were defined as spikes without a neighboring spike within 10 ms. STAs were calculated by reverse correlating each spike with the preceding white noise stimuli (Chichilnisky, 2001; Schwartz et al., 2006). To identify tuned neurons, we used a shuffled STA (generated by randomly circularly shuffling the timing of the stimuli with respect to the spikes) to compute a z-scored significance. The maximum absolute z-score across spatial locations and temporal lags was compared against a null distribution generated from the circular shifts. P values were corrected across neurons separately for each spike type using the Benjamini–Hochberg procedure (q < 0.05).

To quantify the spatial similarity of tonic and burst receptive fields, we calculated the Pearson correlation between tSTAs and bSTAs at the peak temporal lag of the tSTA. To control for differences in sampling noise, we randomly subsampled tonic spikes to match the number of burst events and calculated the spatial correlation between STAs derived from the sampled and remaining tonic spikes. This procedure was repeated 100 times. Observed tonic–burst correlations exceeding the fifth percentile of this control distribution were considered consistent with a shared spatial receptive field.

Tuning latency was defined as the time at which the STA first reached an absolute z-score of 3 at the peak spatial location, calculated by linear interpolation between stimulus frame centers.

### Receptive field mapping

Classical receptive fields were mapped using white noise (see above) and Gabor stimuli. For each neuron, we computed the evoked response (average firing rate from 0 to 500 ms) to Gabor stimuli at each spatial location. We next generated a null distribution by computing the evoked response after shuffling the location across all Gabor presentations. We considered neurons receptive field tuned if they exhibited a significant evoked response at any spatial location (P < 0.05 compared to the shuffle distribution) and their evoked response was significantly greater than the pre-stimulus baseline (average firing rate 100 ms before stimuli presentation). We defined the classical receptive field as the position at which each RF tuned neuron responded maximally to Gabor stimuli. Only Gabor stimuli ≤ 20° in size were used for receptive field mapping.

### Inverse tuning

For all neurons with a classical receptive field, we calculated the evoked response to inverse stimuli centered at the classical RF location. Neurons were considered inverse tuned if their cRF centered inverse response (of any size) was significantly greater than baseline (100 ms preceding) and the evoked response to full-field stimuli. We did not approximate the response to full-field stimuli using Gabor or inverse stimuli of different sizes.

### Response latency

To estimate response latency, we calculated the smoothed firing rate and burst fraction for grating stimuli presented in each neuron’s cRF as described above. We defined the response latency as the half-peak time of the first peak for both firing rate and burst fraction. For burst latency comparisons, we excluded units which did not exhibit a significant burst fraction peak. For analyses in Fig. 2, we considered neurons to be early bursting if their burst fraction response latency was ≤ 150 ms.

We performed an unsupervised categorization of response latency using k-means clustering of each neuron’s firing rate and burst fraction latencies. The optimal number of clusters was determined by calculating the within-cluster sum of squares (inertia) across different cluster sizes (Extended Data Fig. 3).

### Poisson model

We used an inhomogeneous Poisson spiking model to examine whether Gabor-evoked bursting could be explained by firing rate (Extended Data Fig. 6). We simulated the spiking response of individual neurons using a Poisson model matched to each neuron’s smoothed firing rate response (Marmarelis and Berger, 2005). Burst spike rates and burst fractions were calculated from simulated spike trains using the same criteria as for the recorded data. Model error was calculated as the difference between observed and predicted burst spike rates or burst fractions for individual neurons. Population model error was calculated as the mean absolute error across neurons.

### Optogenetic inhibition

To identify optogenetically inhibited neurons, we compared the baseline corrected firing rates (trial averaged) across opto and non-opto trials. For sessions in which multiple LED powers were delivered, we used the maximum power to identify inhibited neurons. Only neurons which were significantly inhibited were included in subsequent analyses.

### Behavioral state

Stationary trials were defined as trials without detectable treadmill movement, and running trials as those in which mean treadmill speed exceeded the median nonzero speed for that recording session. Firing rate and burst fraction were calculated during Gabor stimulation (0–500 ms after stimulus onset) and during the intertrial interval (−300 to 0 ms). Locomotor state during the intertrial interval was classified using the same criteria applied to this window. To control for differences in stimulus sampling across locomotor states, responses were calculated separately for each stimulus condition and combined using identical weights across states. For burst fraction comparisons, stationary trials were randomly subsampled to match the number of running trials, and burst fractions were averaged over 200 repetitions. We included visually responsive neurons with at least five running trials. Burst fraction analyses additionally required at least 20 spikes in each locomotor state within the respective analysis window.

Whisker motion energy and pupil position were extracted using FaceMap (Syeda et al., 2024). Non-whisking trials were defined as trials in which whisker motion energy remained below a session-specific threshold determined using Otsu’s method. Pupil position was smoothed using a 50 ms moving average, and pupil-stable trials were defined as trials in which the pupil center remained within two standard deviations of its median position along both axes. For both analyses, we required valid tracking measurements for at least 80% of frames within the behavioral state window. Gabor and inverse responses were recalculated using only trials satisfying these criteria, and neurons with fewer than ten qualifying trials of either stimulus type were excluded.

### Statistics

Statistical analyses were performed in Python and MATLAB. For parametric comparisons, we used Student’s t-tests for paired and independent samples. For nonparametric comparisons, we used Mann–Whitney U tests for independent samples and Wilcoxon signed-rank tests for paired samples. Comparisons across multiple paired conditions were performed using Friedman tests where indicated. Additional permutation and bootstrap procedures are described in the relevant Methods subsections. Bonferroni correction was applied for multiple comparisons where appropriate. Error bars and shading represent the standard error of the mean or 95% confidence intervals, as specified in the figure legends.

## Acknowledgements

We thank the members of the Harnett laboratory for comments on the manuscript. V.D.T. was supported by the Jerome Y. Lettvin Fellowship, the MathWorks Science Fellowship and the Janet and Sheldon Razin Fellowship. C.E.Y. was supported by the Life Science Research Fellowship. R.M. was supported by the Emilio Bizzi Fellowship, the MathWorks Science Fellowship, and the Friends of the McGovern Institute Fellowship. M.T.H. was supported by the NIH (R01NS106031, R01NS113079, and R01MH135141) and by the Vallee Foundation Scholars.

## Contributions

V.D.T. and M.T.H. designed the experiments. V.D.T. performed extracellular experiments, analyzed the data, and prepared the figures. C.E.Y. and R.M. performed in vivo patch clamp recordings. M.N.H. helped with data analysis. S.G. performed surgeries, animal habituation, histology, and behavioral analyses. V.D.T. and M.T.H. wrote the manuscript. M.T.H. supervised all aspects of the project.

## Extended Data

**Extended Data Figure 1.**
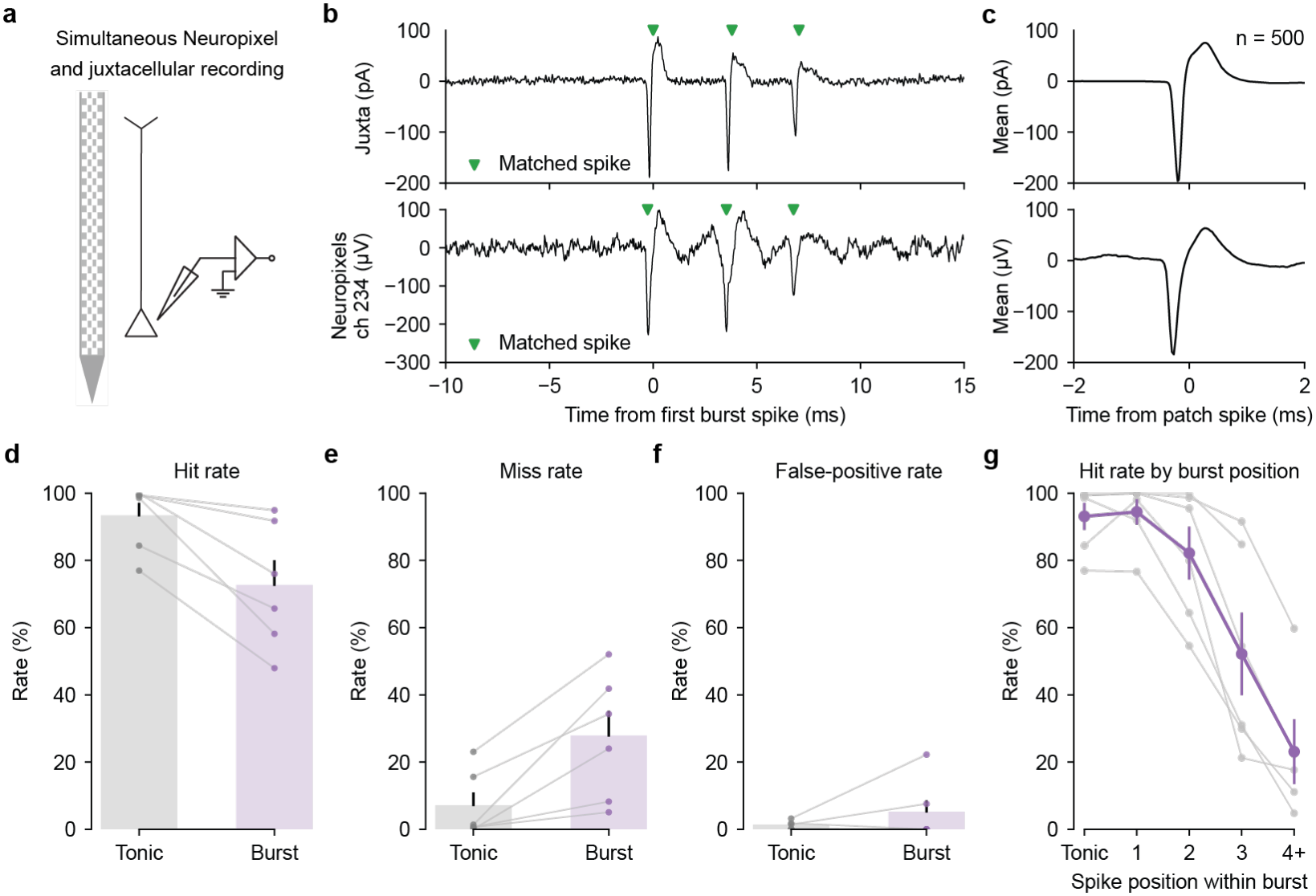
Validation of extracellular burst detection using simultaneous juxtacellular and extracellular recordings. Data were reanalyzed from a publicly available dataset of simultaneous juxtacellular and Neuropixels recordings (Marques-Smith et al., 2018). **a.** Schematic of simultaneous juxtacellular and Neuropixels recordings from the same cortical neuron. **b.** Example burst recorded juxtacellularly (top) and on the peak extracellular channel of the corresponding sorted unit (bottom). Green triangles indicate spikes matched between recording modalities. **c.** Mean waveforms (± s.e.m.) of 500 matched spikes from the neuron in b, aligned to the juxtacellular spike time. **d.** Fraction of juxtacellularly identified tonic and burst spikes detected extracellularly (n = 6 neurons; two-sided paired Wilcoxon signed-rank test, P = 0.031). **e.** Miss rate for tonic and burst spikes (P = 0.031). **f.** Fraction of extracellularly identified tonic and burst spikes without corresponding spikes in the juxtacellular recording (P = 0.81). **g.** Extracellular spike detection rate as a function of spike position within juxtacellularly identified bursts. Gray lines indicate individual neurons. Purple indicates mean ± s.e.m. (n = 6 neurons, except for the fourth and subsequent burst spikes, n = 5). Statistical comparisons in d–f were performed using two-sided paired Wilcoxon signed-rank tests.

**Extended Data Figure 2.**
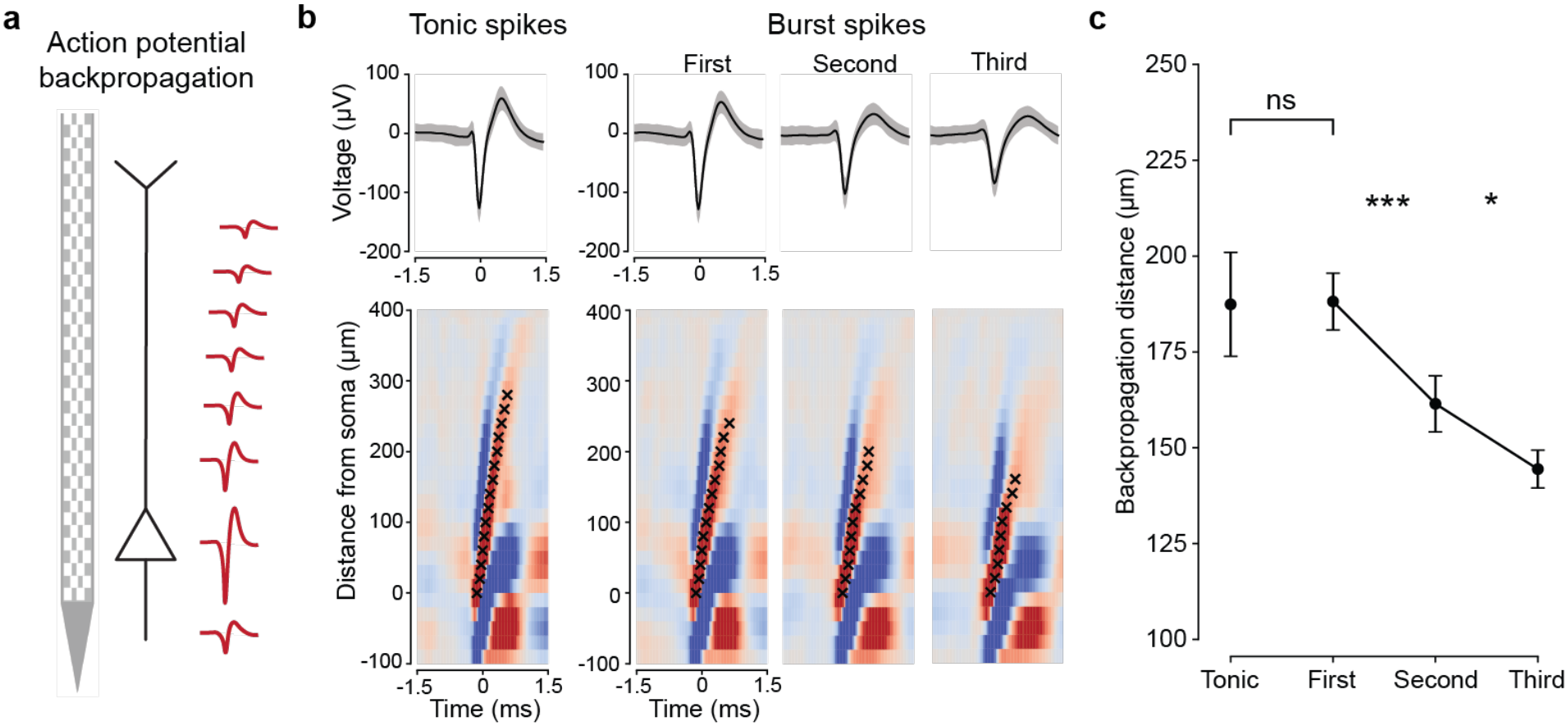
Extracellular action potential backpropagation decrements during burst spiking. **a.** Schematic of backpropagating action potential (bAP) analysis. **b.** Top: averaged waveforms at the peak channel (putative somatic location) for an example L5 neuron, grouped by spike type and position within a burst. Bottom: spike-triggered current source density (CSD) for the corresponding spikes. Markers indicate significant current sources. Color scale represents bootstrapped z-scores clipped at ±4 (see Methods). **c.** Backpropagation distance as a function of spike type and position within a burst for L5 neurons (n = 27 neurons, 7 mice). Two-sided paired Wilcoxon signed-rank tests with Bonferroni correction: tonic versus first burst spike, P = 0.623; first versus second burst spike, P = 5.02 × 10⁻⁴; second versus third burst spike, P = 0.0204.

**Extended Data Figure 3.**
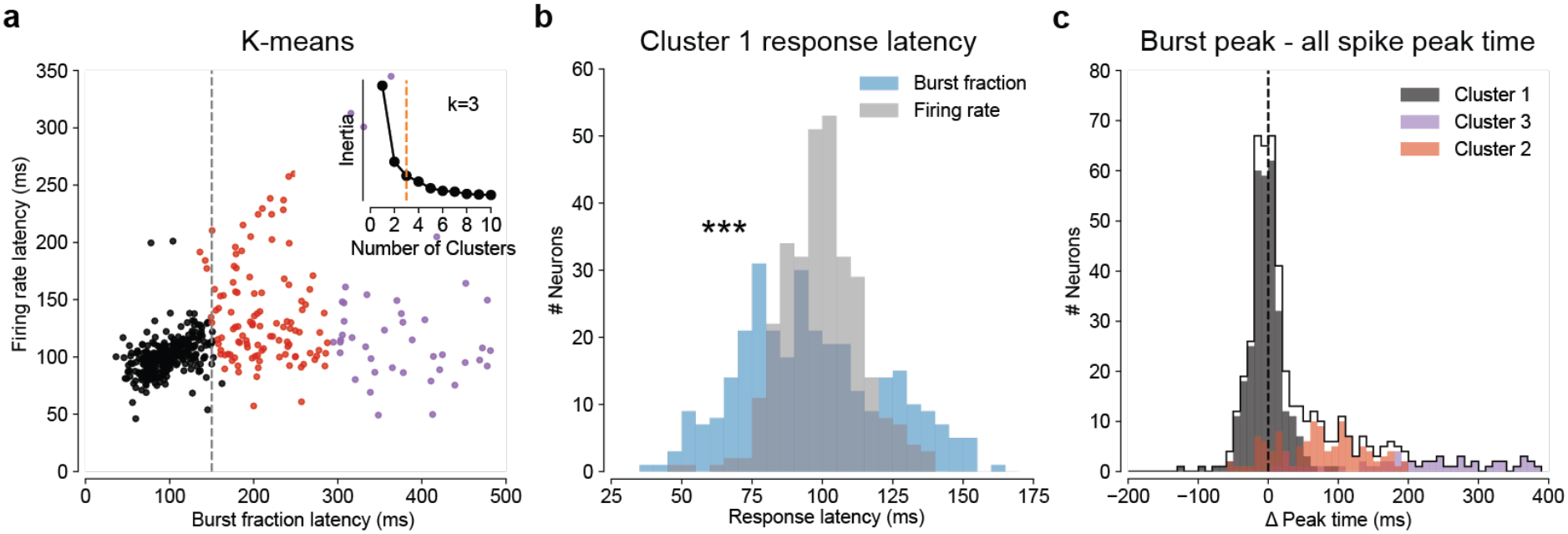
Unsupervised detection of early bursting neurons. **a.** K-means clustering of burst fraction vs firing rate latency for all neurons with a bursting response (n = 481 neurons). Inset: selection of clusters based on within-cluster sum of squares. **b.** Distribution of burst fraction and firing rate latencies, as in Fig. 2g, for early-bursting neurons identified by k-means clustering (cluster 1, n = 309 neurons; P < 0.0001). **c.** Distribution of the difference between burst fraction and firing rate latencies for neurons in each cluster.

**Extended Data Figure 4.**
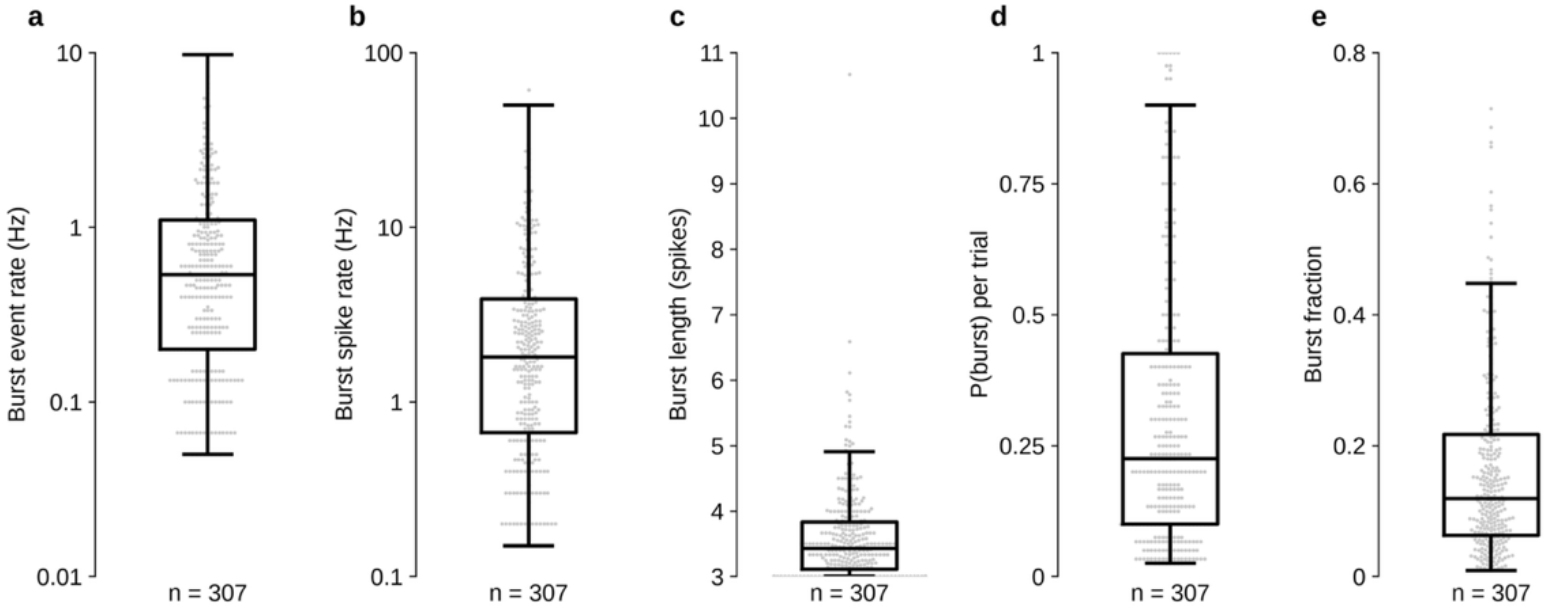
Characterization of Gabor-evoked bursts. **a.** Burst event rate, defined as the number of burst events per second. **b.** Burst spike rate, defined as the number of spikes occurring within bursts per second. **c.** Burst length, quantified as the number of spikes per burst event. **d.** Burst probability per trial, defined as the fraction of trials containing at least one burst. **e.** Burst fraction, defined as the fraction of all spikes that occurred within bursts. All metrics were calculated over the full Gabor presentation (0–500 ms) for early-bursting neurons (n = 307 neurons, 7 mice).

**Extended Data Figure 5.**
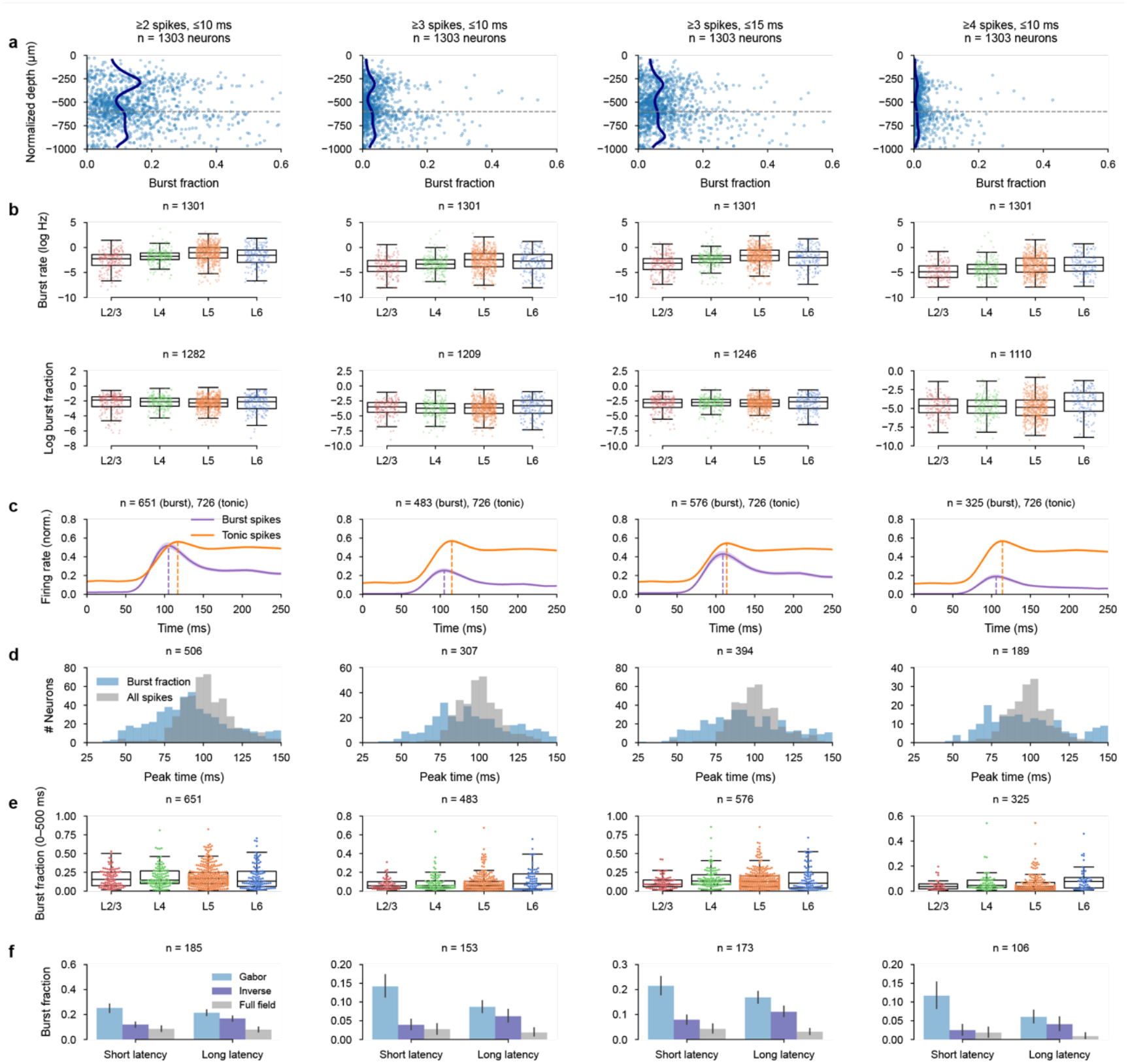
Principal findings are robust to alternative definitions of burst firing. Columns from left to right show analyses performed using four burst definitions: ≥2 spikes with ISIs ≤10 ms, ≥3 spikes with ISIs ≤10 ms (the primary definition used throughout the manuscript), ≥3 spikes with ISIs ≤15 ms, and ≥4 spikes with ISIs ≤10 ms. **a.** Burst fraction as a function of normalized cortical depth (as in Fig. 1e). **b.** Burst spike rate (top) and burst fraction (bottom) across cortical layers (as in Fig. 1f). **c.** Population PSTHs of burst spikes (purple) and tonic spikes (orange) during Gabor stimulation (as in Fig. 2d). Each neuron’s PSTHs were normalized to the maximum of its tonic spike PSTH. Lines indicate the mean; shading represents s.e.m.; dashed vertical lines indicate peak times. **d.** Distributions of burst fraction (blue) and firing rate (gray) latencies for early-bursting neurons (first burst fraction peak within 150 ms of Gabor onset; as in Fig. 2g). Two-sided paired Wilcoxon signed-rank tests, P = 6 × 10⁻²⁷, 1 × 10⁻⁵, 1 × 10⁻¹⁰, and 0.035, respectively. **e.** Gabor-evoked burst fraction across cortical layers (0–500 ms after stimulus onset; as in Fig. 2h). **f.** Burst fraction during Gabor (light blue), inverse (purple), and full-field (gray) stimulation in the short- (50–150 ms) and long-latency (150–500 ms) response windows (as in Fig. 3f). Bars indicate the mean; error bars represent 95% bootstrap confidence intervals. Short-latency Gabor versus inverse responses: two-sided paired Wilcoxon signed-rank tests with Bonferroni correction for six comparisons, P = 4 × 10⁻¹², 3 × 10⁻¹⁰, 4 × 10⁻¹⁰, and 3 × 10⁻⁸, respectively. Sample sizes are indicated in each panel.

**Extended Data Figure 6.**
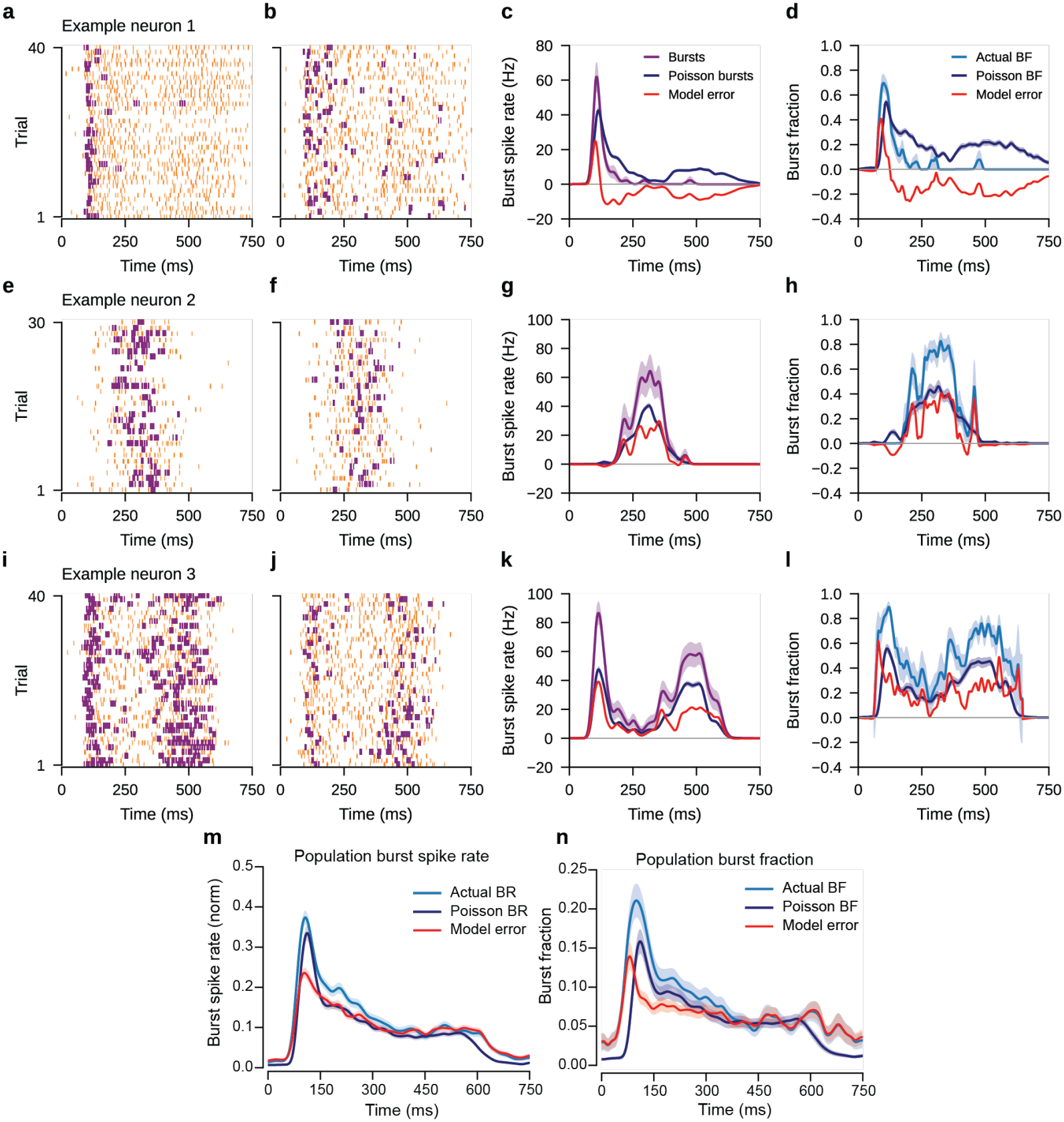
A firing rate-matched Poisson model does not capture the dynamics of visually evoked bursting. **a.** Raster plot of tonic spikes (orange) and burst spikes (purple) for an example neuron during RF-centered Gabor stimulation. **b.** Raster plot of simulated spike trains generated using an inhomogeneous Poisson model matched to the time-varying firing rate of the neuron in a. The same burst criteria were applied to the observed and simulated spike trains. **c.** Observed and Poisson-predicted burst spike rates for the neuron in a. Model error (red) indicates the difference between observed and predicted burst spike rates. **d.** As in c, but for burst fraction. **e–h, i–l.** As in a–d, but for two additional example neurons. **m.** Population observed and Poisson-predicted burst spike rates (n = 481 neurons). Model error (red) indicates the mean absolute difference between observed and predicted burst spike rates across individual neurons. **n.** As in m, but for burst fraction.

**Extended Data Figure 7.**
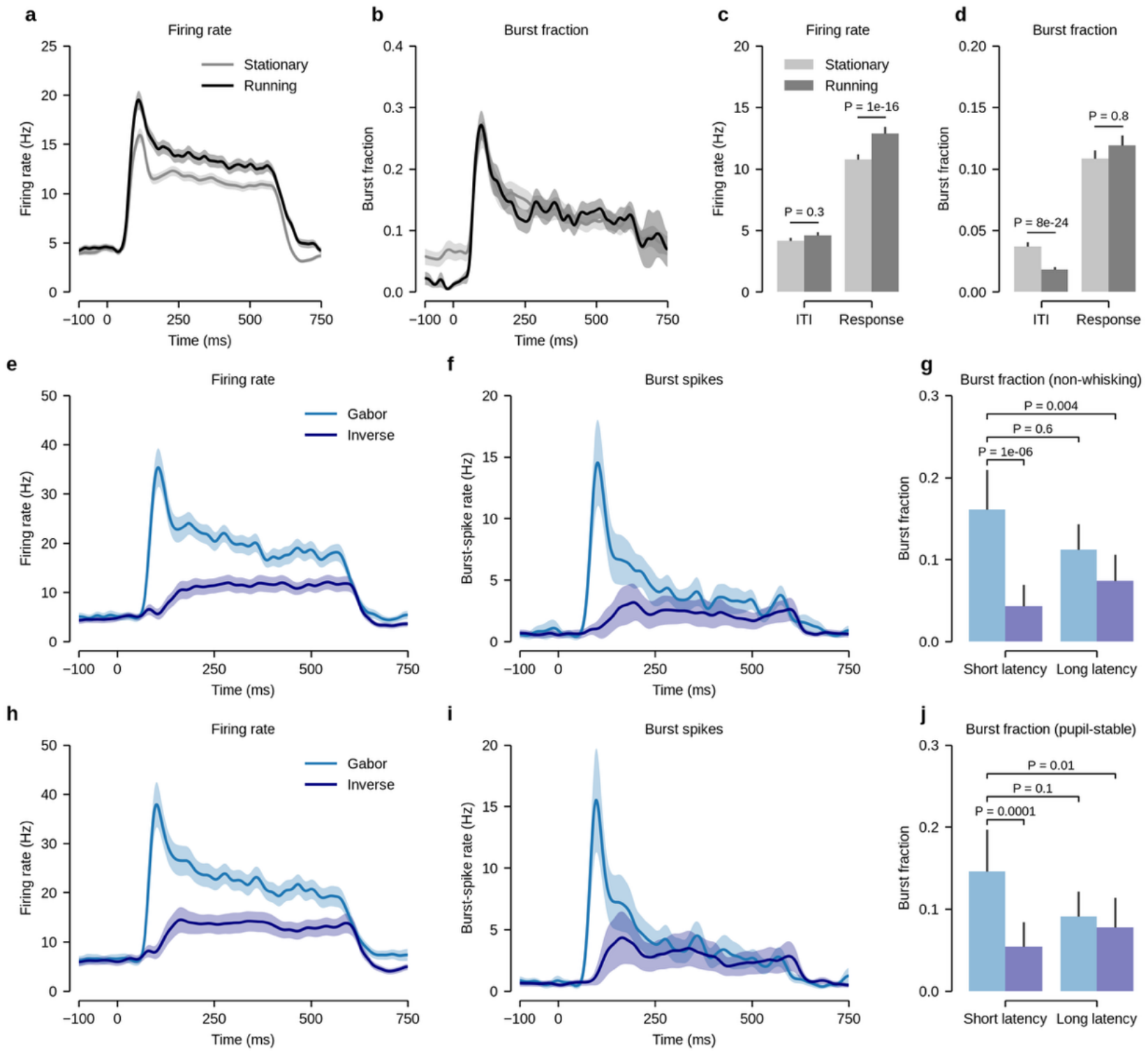
Visually evoked burst firing is robust across behavioral states. **a.** Population firing rate in response to Gabor stimuli during stationary and running trials (n = 338 neurons, 6 mice). **b.** Population burst fraction during the same trials as in a. **c.** Mean firing rate during the intertrial interval (ITI; −300 to 0 ms) and visual response (0–500 ms) for stationary and running trials (two-sided paired Wilcoxon signed-rank tests: ITI, P = 0.29; response, P = 1.2 × 10⁻¹⁶). **d.** Burst fraction during the same time windows as in c (two-sided paired Wilcoxon signed-rank tests: ITI, n = 289 neurons, P = 8.5 × 10⁻²⁴; response, n = 288 neurons, P = 0.84). Only neurons with at least 20 spikes in each locomotor state within the respective time window were included in d. **e.** Population firing rate in response to RF-centered Gabor and inverse stimuli during non-whisking trials (n = 74 neurons, 4 mice). **f.** Population burst spike rate during the same trials as in e. **g.** Burst fraction during the short- (50–150 ms) and long-latency (150–500 ms) responses to Gabor and inverse stimuli (two-sided paired Wilcoxon signed-rank tests with Bonferroni correction: short-latency Gabor versus short- and long-latency inverse, P = 1.1 × 10⁻⁶ and P = 0.0037, respectively). **h–j.** As in e–g, but restricted to trials with stable pupil positions (n = 63 neurons, 4 mice; short-latency Gabor versus short- and long-latency inverse, P = 1.4 × 10⁻⁴ and P = 0.011, respectively).

**Extended Data Figure 8.**
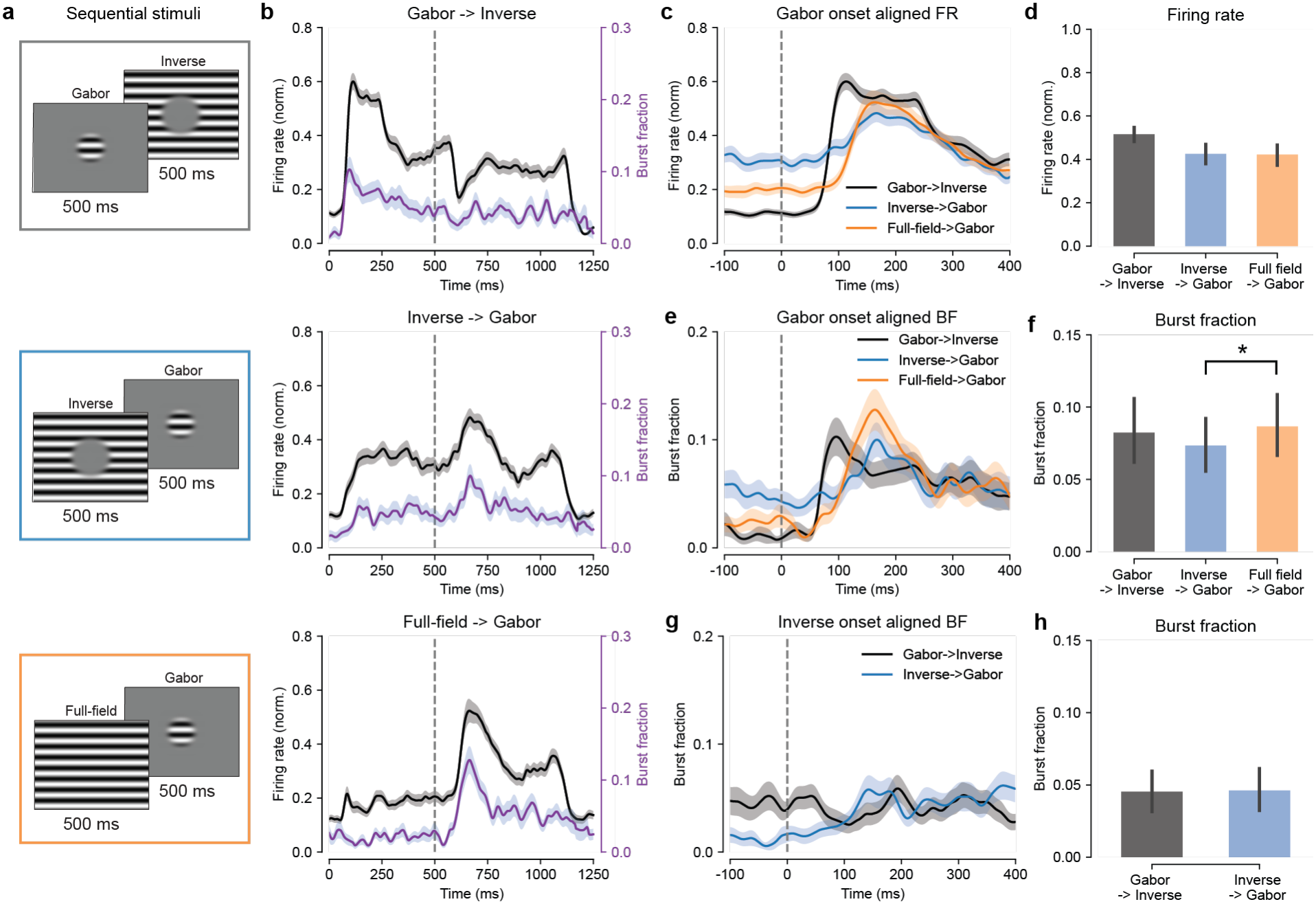
Prior contextual stimulation does not enhance subsequent burst recruitment. **a.** Sequential visual stimulus battery. Inverse stimuli were presented directly following retinotopically matched Gabor stimuli, and vice versa. As an additional control condition, Gabor stimuli were presented directly following full-field stimuli. Each stimulus was presented for 500 ms, with a jittered gray-screen interval between stimulus pairs. **b.** Population firing rate (black) and burst fraction (purple) for the three stimulus sequences. Dashed vertical lines indicate the transition between stimuli. **c.** Population firing rate aligned to Gabor onset (n = 130 neurons, 4 mice). **d.** Mean normalized firing rate between 75 and 275 ms after Gabor onset. **e.** Population burst fraction aligned to Gabor onset. **f.** Mean burst fraction over the same time window as in d (two-sided paired Wilcoxon signed-rank test, inverse versus full-field preceding stimuli, P = 0.035). **g.** Population burst fraction aligned to inverse stimulus onset. **h.** Mean burst fraction for the responses shown in g.

**Extended Data Figure 9.**
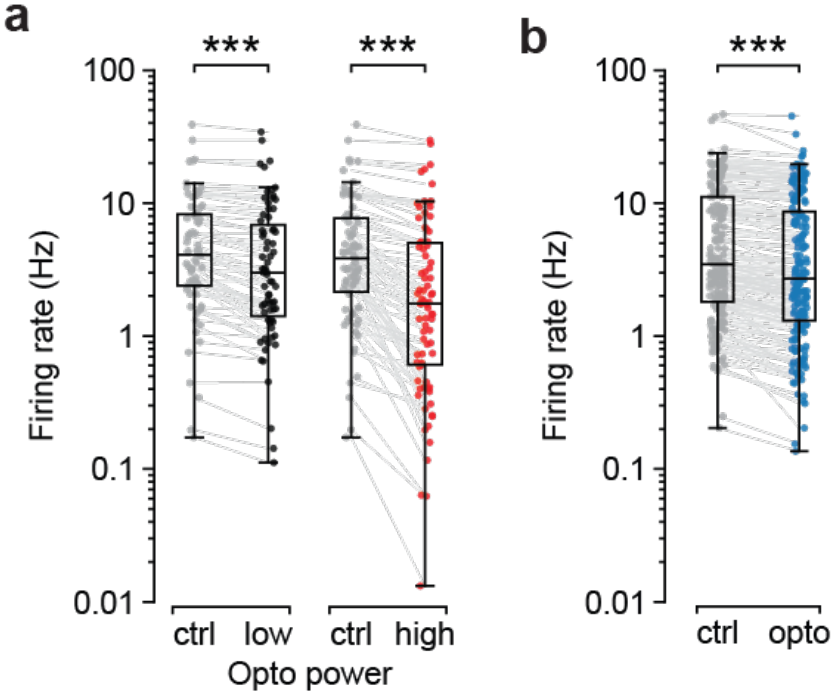
Firing rates during control and optogenetic perturbation trials. **a.** Firing rates during control and optogenetic inhibition of eNpHR3.0-expressing neurons at low (n = 71 neurons, 6 mice) and high (n = 81 neurons, 7 mice) illumination powers. **b.** Firing rates during control and NDNF interneuron activation trials (n = 197 neurons, 3 mice). Lines connect paired measurements from individual neurons. Firing rates were significantly reduced in all three optogenetic conditions (P < 0.001; two-sided paired Wilcoxon signed-rank tests with Bonferroni correction).

**Extended Data Figure 10.**
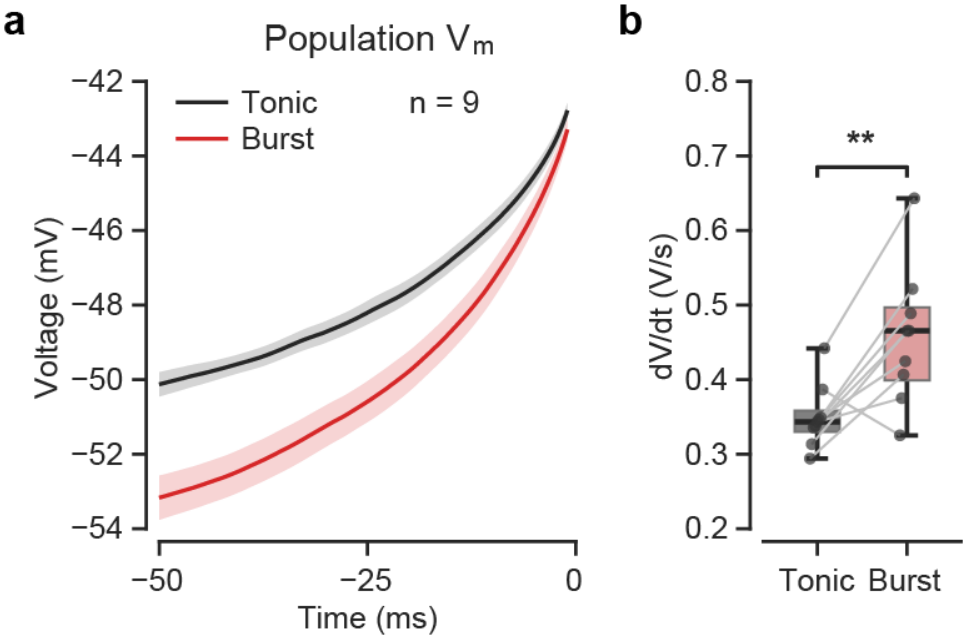
Rapid pre-burst depolarization persists after restricting analyses to isolated spiking events. **a.** Population pre-spike V_m_ for tonic spikes and burst onsets, as in Fig. 5d, but restricted to events preceded by at least 300 ms of silence (n = 9 neurons). **b.** Mean pre-spike dV/dt for the same events, as in Fig. 5e. Bursts were preceded by significantly steeper depolarization than isolated tonic spikes (two-sided paired t-test, P = 0.0043). Lines connect paired measurements from individual neurons.

